# Genomic analyses of aquatic fungus *Blastocladia* reveal a facultative aerobe with constitutive lactate fermentation

**DOI:** 10.64898/2026.12.08.772369

**Authors:** Yi-Hong Ke, Timothy Y. James

## Abstract

Adaptation toward specialized niches has facilitated repeated evolution of anaerobiosis in eukaryotes. The fungus *Blastocladia* grows in stagnant water and has been considered an obligate fermenter, because it was found to convert glucose to lactate at the same yield aerobically and anaerobically. We isolated *B. pringsheimii* into pure culture and sequenced the first genome and transcriptome of this genus to understand how it evolved this remarkable capacity. To our surprise, genomic analysis shows that *B. pringsheimii* carries a complete set of nuclear and mitochondrial genes for oxidative respiration from glycolysis to oxidative phosphorylation, and the mitochondrial genes have no signature of relaxed purifying selection. The genes for aerobic respiration are up-regulated in the presence of oxygen, suggesting that the respiratory apparatus remains functional and is adaptively deployed. The transcriptome shows that the gene for the fermentative exit to lactate, D-lactate dehydrogenase, is abundantly and invariantly expressed regardless of the oxygen level, likely granting the same advantage on sugar-rich fruits as observed in Crabtree-positive yeasts. Comparative genomics with a comprehensive search for typical pathways of anaerobiosis across the phylum shows that *Blastocladia* has gained no new anaerobic pathway, but increased copies of lactate and succinate synthesizing enzymes. Therefore, the strong anaerobic growth and fermentation in *Blastocladia* are an amplification of the ancestral capacity, not a pathway acquisition seen in other anaerobic eukaryotic lineages. The pattern presented in *B. pringsheimii* opens a new model of genomic adaptation in stagnant water to be tested with other species.

**Significance statement:** The aquatic fungus *Blastocladia*, a common member in oxygen-poor habitats in stagnant water and is the type genus of the phylum, has been considered an obligate fermenter for nearly eighty years, but the absence of molecular biology data left this interpretation untested. We sequenced and annotated its genome, mitochondrial genome and transcriptome and found a complete aerobic respiratory pathway that is maintained by natural selection and regulated by oxygen, alongside an expansion of genes for lactate fermentation that are expressed constitutively. We propose that this physiological strategy is adaptive as analogous to the evolution of aerobic fermentation in Crabtree-positive yeasts found in similar environments.

## Introduction

Eukaryotes have repeatedly and independently adapted to colonize specialized niches, including oxygen-poor habitats in sediments, hypoxic waters, and the interiors of animals and plants (Müller et al. 2012; Stairs et al. 2015; Muñoz-Gómez 2023). Well-established cases of environmental anaerobiosis in *Giardia*, *Trichomonas*, *Entamoeba*, breviates, ciliates, *Blastocystis* and the gut fungi in Neocallimastigomycota are distributed across the lineages of the eukaryotic tree (Müller et al. 2012; Stairs et al. 2015; Roger et al. 2017). Even animals have evolved this capacity, as seen in the common liver fluke (*Fasciola hepatica*), the pig roundworm (*Ascaris suum*) and the blue mussel (*Mytilus edulis*) (Holwerda and De Zwaan 1980; Tielens et al. 1984; Saruta et al. 1995). The most prominent adaptation in most lineages occurs in mitochondria. Instead of outright loss, mitochondria were remodeled to utilize alternative pathways to continue to serve the energy generation function without using oxygen as the terminal electron acceptor. Remodeled mitochondria form a continuum that runs from anaerobic mitochondria without H_2_ production, to hydrogenosomes that produce H_2_ without an electron transport chain or a genome, to completely degenerated mitosomes (Müller et al. 2012; Roger et al. 2017). The genes enabling anaerobiosis can be inherited from the eukaryotic common ancestor (Martin and Müller 1998), or acquired from bacteria by horizontal gene transfer (Andersson et al. 2003; Stairs et al. 2011; Stairs et al. 2018). Obligate anaerobes tend to dismantle the respiratory chain step by step, frequently starting with complexes I and IV (Müller et al. 2012; Gawryluk and Stairs 2021), while facultative anaerobes such as *Chlamydomonas* keep their aerobic machinery and switch to fermentation only when oxygen is scarce (Atteia et al. 2013). Some *Saccharomyces* yeasts have developed novel regulation of their ancestral ethanol pathway so it runs even when oxygen is abundant (Hagman et al. 2013; Dashko et al. 2014).

The aquatic fungus *Blastocladia* was reported to grow in the complete absence of oxygen, and for half a century it has been debated whether it is an obligate fermenter (Held et al. 1969; Emerson and Natvig 1981a; Gleason and Gordon 1989; Powell 2017). Species in the genus are water molds of stagnant and slow-flowing fresh water, where they colonize submerged fleshy fruits and decaying twigs. They form white pustules of thalli anchored by rhizoids in habitats usually overgrown by bacteria and presumed to be poor in oxygen and rich in carbon dioxide (Emerson and Cantino 1948; Held et al. 1969; Emerson and Natvig 1981b; Gleason et al. 2002; Powell 2017). The first species of the genus, *Blastocladia pringsheimii* Reinsch was described in 1877 (Reinsch 1877), which later became the type for the phylum Blastocladiomycota (James et al. 2014; Powell 2017). Despite this standing, *Blastocladia* is almost unknown at the sequence level. A single ribosomal DNA sequence exists for each of two species (Porter et al. 2011), and neither ITS barcode sequence nor genome is available for any member of the genus.

The best-known feature of *Blastocladia* is its fermentative ability. In pure culture, *B. pringsheimii* converts glucose to lactic and succinic acids, releases no carbon dioxide, and grows at oxygen tension below 1 mm-Hg (Emerson and Cantino 1948). Adding oxygen has little effect on lactate production, with more than four fifths of the carbon from glucose recovered as lactate under ambient air and under nitrogen alike (Cantino 1949). It was reported that two cultured species contained only traces of a cytochrome b and lacked typical cristate mitochondria, so the studies concluded that *Blastocladia*, like the unrelated oomycete *Aqualinderella fermentans* living in similar habitats, had become an obligate fermenter after evolving in stagnant waters (Held et al. 1969; Emerson and Natvig 1981b). Later observations sit uneasily with this conclusion. Improved fixation revealed cristate mitochondria in the zoospores of *B. ramosa* (Lingle and Barstow 1983) and throughout the thallus of *B. pringsheimii* (Gleason et al. 2002). It was also later confirmed that the two cultured species can grow in strict anaerobic condition in media containing glucose, although *B. pringsheimii* can grow minimally on glycerol as the sole carbon source in ambient air but not without oxygen, which an obligate fermenter would not do (Gleason and Gordon 1989). It was suggested that *Blastocladia* may be in the process of losing pathways of aerobic metabolism and that the matter could not be settled without molecular data (Gleason et al. 2002).

Blastocladiomycota occupy a pivotal position among the zoosporic fungi, placed closer to the Dikarya than to the Chytridiomyceta (James et al. 2006; Amses et al. 2022). They retain patchy traits otherwise associated with non-dikaryotic fungi, including the use of selenocysteine as an amino acid, the presence of the elongation factor-like protein EFL, and the ancestral regulators of the cell cycle (Keeling and Inagaki 2004; Medina et al. 2016; Mariotti et al. 2019; Amses et al. 2022). Genomes are available for a handful of species in the phylum, spanning free-living saprobes and obligate parasites (Grigoriev et al. 2013; Leonard et al. 2022; Ettinger et al. 2023). A genome of *Blastocladia* would also allow the fermentation question to be addressed in the terms now used for other eukaryotes, since other eukaryotic lineages that adapted to anaerobic environments have repeatedly remodeled their mitochondria, and the transition leaves recognizable signatures in their genomes, including gaining acetate:succinate CoA-transferase (ASCT), fumarate reductase (FRD), and rhodoquinone biosynthesis protein A (rquA) for malate dismutation, gaining pyruvate:ferredoxin oxidoreductase (PFO) and [FeFe]-hydrogenase (Hyd) that participate in using protons as the electron acceptor and produce H_2_, using pyruvate:formate lyase (PFL) to produce acetyl-CoA without accumulating NADH, and losing genes encoding cytochrome complexes (Hug et al. 2010; Stairs et al. 2011; Müller et al. 2012; Youssef et al. 2013; Murphy et al. 2019).

Here we report a contiguous long-read genome assembly and RNA-seq-guided annotation for *B. pringsheimii* YHK116 (Fig. 1), isolated from a pond in southeastern Michigan. To interpret the fermentative and respiratory behavior of this species from its genome, we reconstructed its canonical energy metabolism pathways as well as the common pathways gained in anaerobic eukaryotes from the nuclear genome, mitochondrial genome, and transcriptome, and then compared them to the published Blastocladiomycota genomes. We hypothesized that, as a species specialized in anaerobic environments and an obligate fermenter, *B. pringsheimii* would (1) have lost cytochrome-encoding genes in the mitochondrial genome (2) be enriched in enzymes for fermentation and (3) have gained enzymes and pathways within mitochondria that are more efficient in anaerobic energy production than the ancestral fermentation capacity.

**Figure 1.**
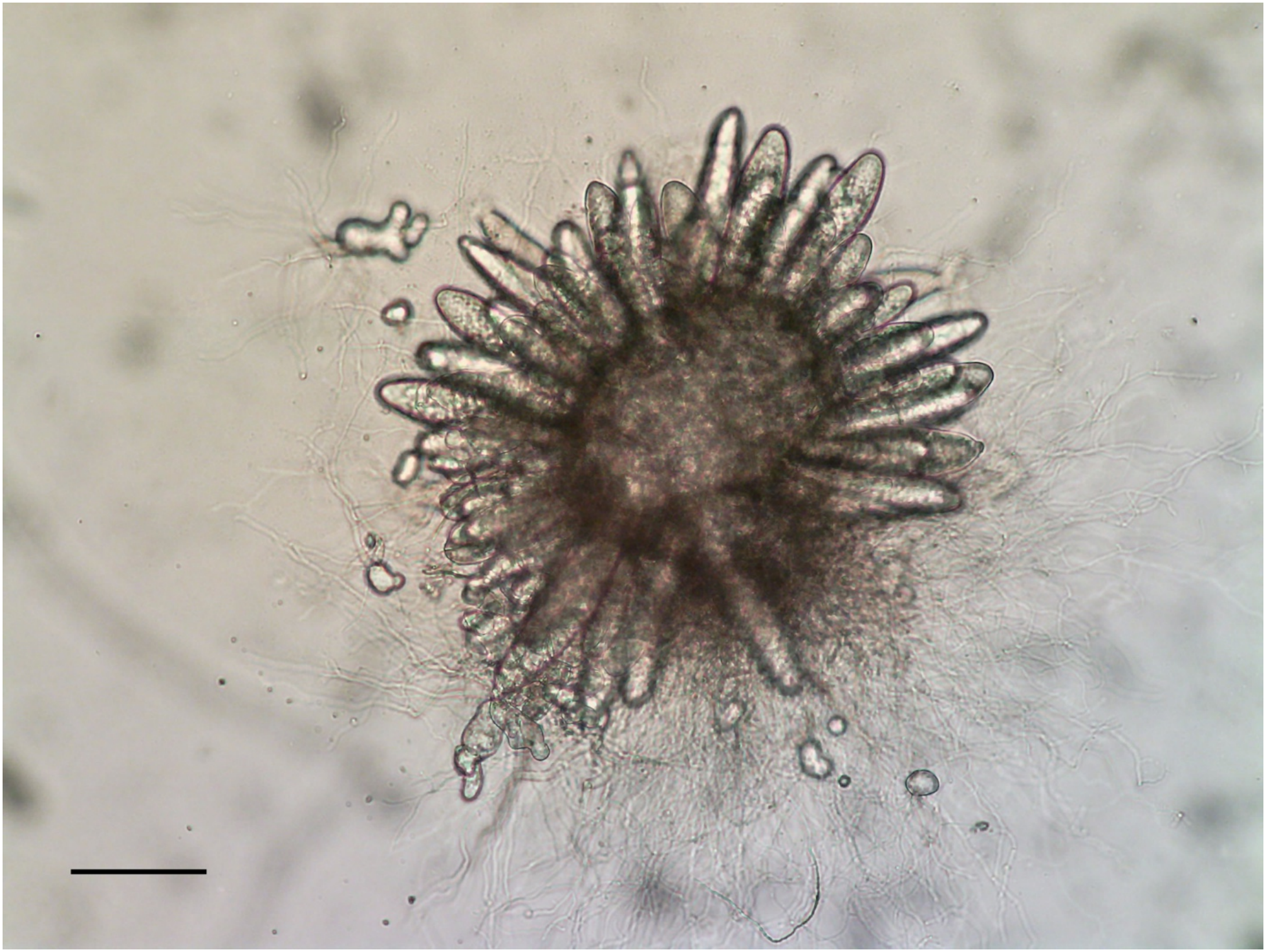
Thallus of *Blastocladia pringsheimii*. Whole thallus with rhizoids and sporangia under transmitted light microscopy. Scale bar 50 µm.

## Results

### Long-read sequencing yields a contiguous, highly heterozygous diploid genome for Blastocladia

Nanopore long reads polished with Illumina data yielded a final 30.61 Mb haploid assembly of *B. pringsheimii* YHK116 in 126 contigs, with an N50 of 416.6 kb and a longest contig of 1.17 Mb (Fig. S1-S2). The two nanopore runs together yielded 2.31 Gb sequences, representing about 75x coverage of the final assembly. *Genomescope* modelling of the Illumina k-mer spectrum fits at p = 2 (Fig. S3), and the smudgeplot dominated at B/(A+B) = 0.5 and at twice genome depth (Fig. S4), indicating that the sequenced *B. pringsheimii* genome was diploid. The primary *canu* (Koren et al. 2017) assembly spanned 50.01 Mb in 449 contigs and contained 76.5% complete and 42.1% duplicated BUSCO markers (Tegenfeldt et al. 2025). The high number of duplicated BUSCO genes plus the inferred diploid k-mer profile suggests that the primary assembly was a diploid assembly of a diploid genome. The redundant haplotigs in the primary assembly were then collapsed by *purge_dups* (Guan et al. 2020). A blob plot of the resultant haploid assembly was assessed for bacterial contamination (Fig. S5). The cloud of contigs centered at GC 64.0% and Illumina read coverage 369x. Two mitochondrial contigs containing mitochondrial genes and showing low GC and depth were removed from the nuclear assembly. One additional small artifact contig (3,336 bp) without Illumina read coverage was removed too. No bacterial contamination contigs were detected. The final assembly contained 126 contigs of 30.61 Mb sequence at 75.7% BUSCO complete and 5.2% duplicated. RNA-seq-guided annotation predicted 12,200 protein-coding genes from the assembly on 13,294 assembled reference transcripts, averaging 1,778 bp per gene and 486 amino acids per protein. SNP density of the genome averaged 15.26 variants per kb with a coefficient of variation of 0.48. Repetitive sequence occupied 16.11% of the assembly, comprising 4,712 interspersed copies from 285 repeat families (Table S1). LTR retrotransposons were the largest classified component at 4.28%, dominated by Gypsy/DIRS1 elements at 3.58%.

### Blastocladia shows no genome reduction, and the low BUSCO completeness of the phylum reflects the marker set

We compared the genomic features of *B. pringsheimii* with eight published Blastocladiomycota genomes, including one *Paraphysoderma sedebokerense in* Physodermatomycetes and 6 genera in Blastocladiomycetes. Across the nine genomes, the genome size ranged from 19.1 Mb in *Blastocladiella britannica* to 41.3 Mb in *Catenaria anguillulae*, and gene number from 7,677 in *Coelomomyces lativittatus* to 13,135 in *Ca. anguillulae* (Fig. 2). *Blastocladia* fell inside that range on every axis, at 30.6 Mb, 12,200 genes and 16.11% repeat content, while it carried the largest CAZyme complement in the comparison. GC content separated the two obligate parasites, *Co. lativittatus* at 32.3% and *P. sedebokerense* at 41.2%, falling far below the 56 to 65% range of the other species. *Co. lativittatus* also had the fewest genes and the fewest CAZymes.

**Figure 2.**
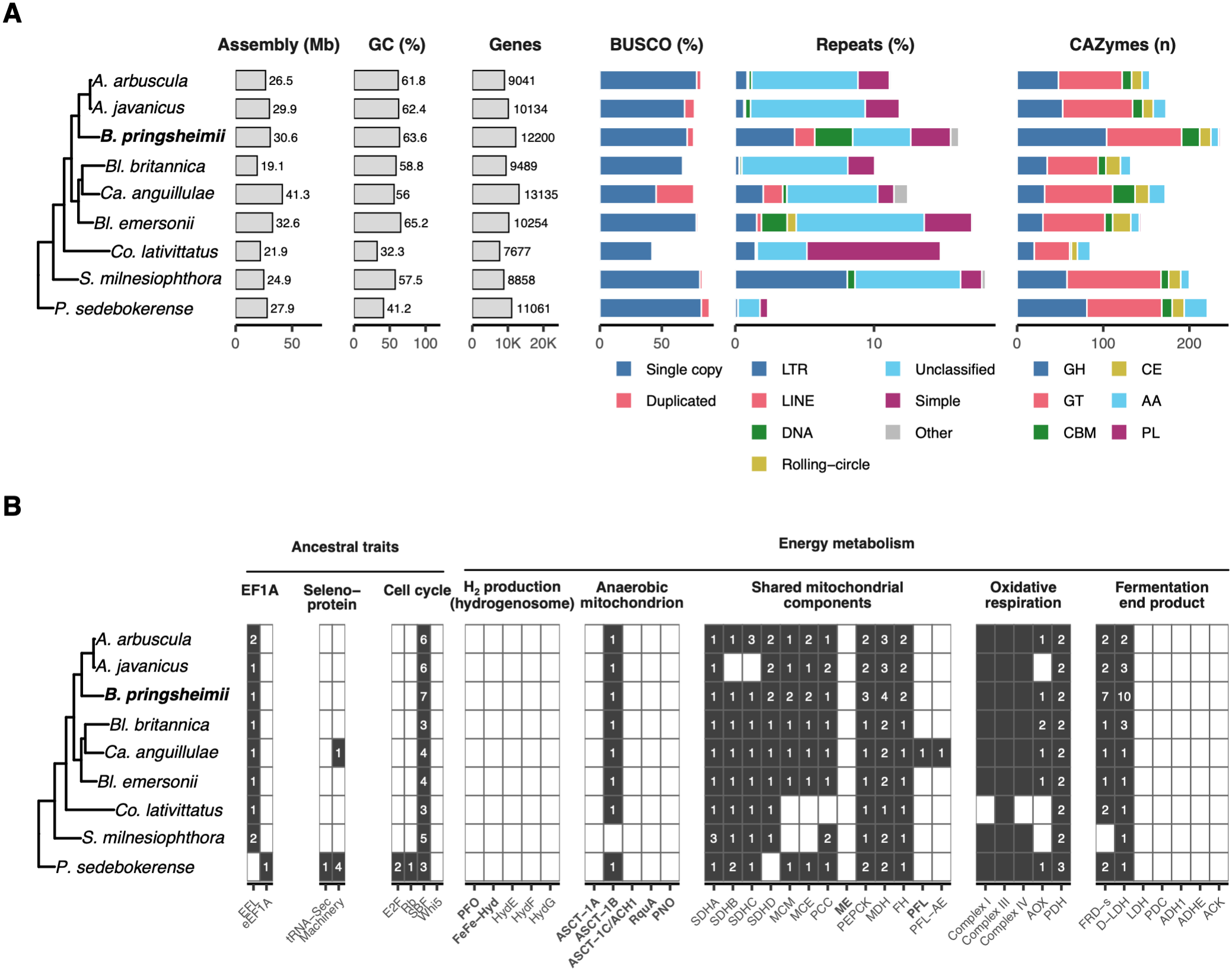
Comparative genome features and marker distributions across Blastocladiomycota. (A) Bar panels give assembly size, GC content, and protein-coding gene number of each genome in the comparison. BUSCO completeness is split into single-copy and duplicated markers, repeat content is resolved by repeat class length as a percentage of the assembly size, and the CAZyme complement is resolved by gene counts of each CAZyme class in distinct colors. (B) Heatmap blocks show the diagnostic enzyme, whose cell is filled if at least one copy of the gene is present in the respective genome, and the gene count printed on the cell. Ancestral traits indicate: the elongation factor in use, EFL against eEF1A, usage of amino acid selenocysteine, and the types of cell cycle regulators E2F, Rb, SBF, and Whi5. Energy metabolism covers the markers for core energy metabolism and common enzymes gained toward the evolution of anaerobiosis. Genomes are ordered by rooted species tree. AA, auxiliary activity; ACK, acetate kinase; ADH1, alcohol dehydrogenase (NADH) class I; ADHE, bifunctional alcohol dehydrogenase E; AOX, alternative oxidase; ASCT-1A, acetate:succinate CoA-transferase subfamily 1A; ASCT-1B, acetate:succinate CoA-transferase subfamily 1B; ASCT-1C/ACH1, acetyl-CoA hydrolase clade; CBM, carbohydrate-binding module; CE, carbohydrate esterase; Complex I, NADH:ubiquinone oxidoreductase; Complex III, cytochrome bc₁ complex; Complex IV, cytochrome c oxidase; D-LDH, D-lactate dehydrogenase; E2F, E2F/DP transcription factor; eEF1A, canonical elongation factor 1-alpha; EFL, elongation factor-like; FeFe-Hyd, iron-only hydrogenase; FH, fumarase; FRD-s, soluble fumarate reductase; GH, glycoside hydrolase; GT, glycosyltransferase; HydE, HydF, HydG, [FeFe]-hydrogenase maturases; LDH, lactate dehydrogenase; LINE, long interspersed nuclear element; LTR, long terminal repeat; MCE, methylmalonyl-CoA epimerase; MCM, methylmalonyl-CoA mutase; MDH, malate dehydrogenase; ME, malic enzyme; PCC, propionyl-CoA carboxylase; PDC, pyruvate decarboxylase; PDH, pyruvate dehydrogenase complex; PEPCK, phosphoenolpyruvate carboxykinase; PFL, pyruvate:formate lyase; PFL-AE, PFL-activating enzyme; PFO, pyruvate:ferredoxin oxidoreductase; PL, polysaccharide lyase; PNO, pyruvate:NADP⁺ oxidoreductase; Rb, retinoblastoma-like protein; SBF, APSES-type SBF transcription factor; SDHA, SDHB, SDHC, SDHD, succinate dehydrogenase flavoprotein, iron-sulphur, and large and small cytochrome b subunits; Whi5, SBF inhibitor Whi5.

The missing BUSCO markers in *fungi_odb12* reflected a lineage-specific loss rather than random absence from incomplete sequencing or assembly. A permutation test recovered 152 markers (13.5%) missing from 7 or more of the 8 genomes in Blastocladiomycetes, far above the permuted expectation of 0.49 marker (Fig. S6-7, Table S2), indicating a strong signal of lineage-specific loss and suggesting that a substantial fraction of *fungi_odb12* applied poorly to the phylum. On the other hand, the 370 observed markers being complete in all genomes were higher than the permutation expectation 74.4, suggesting the markers when actually existing in the species were recovered at a higher rate than the raw BUSCO scores indicated. Removing the 152 markers raised the completeness of *B. pringsheimii* to 87.2%, and that of the other Blastocladiomycetes to 77.6 to 93.9%, except 49.1% in the obligate parasite *Co. lativittatus* (Table S3).

The species tree gave the first genome-scale placement of the type genus of the phylum. The phylogeny based on 18S rDNA sequences confirmed the identity of the genome, where *B. pringsheimii* YHK116 matched to the published *B. pringsheimii* 18S sequence and clustered with the other *Blastocladia* sequence (Fig. S8). The maximum-likelihood phylogenomic trees based on 565,551 amino acid columns from 701 strict single-copy orthologs received 100% bootstrap support (Fig. S9). The topology agreed with the rDNA phylogeny with denser taxon sampling, which placed the clade of *B. pringsheimii* and *B. ramosa* in a monophyletic genus and sister to another monophyletic genus *Allomyces*. Our phylogenomic tree also agreed with the rDNA phylogeny and the broader phylogenomic trees of zoosporic fungi that *Sorochytrium milnesiophthora* is basal to the other groups of the Blastocladiomycetes and then *Co. lativittatus* sister to the rest (Amses et al. 2022; Dirks et al. 2026). Similarly, the polyphyletic nature of *Blastocladiella emersonii* and *Bl. britannica* was reproduced as seen in the previous publications.

### The aerobic route and the mitochondrial genome are both complete

The aerobic route of energy metabolism was complete and expressed at every step in *B. pringsheimii* (Fig. 3). Glycolysis was encoded end to end with all ten Embden-Meyerhof-Parnas enzymes. The pyruvate dehydrogenase complex had all three components present. The TCA (tricarboxylic acid) cycle contained all eight enzymes including the four succinate dehydrogenase subunits and the three components of the 2-oxoglutarate dehydrogenase complex. Both terminal oxidases in Complex III+IV and the alternative oxidase (AOX) were encoded.

**Figure 3.**
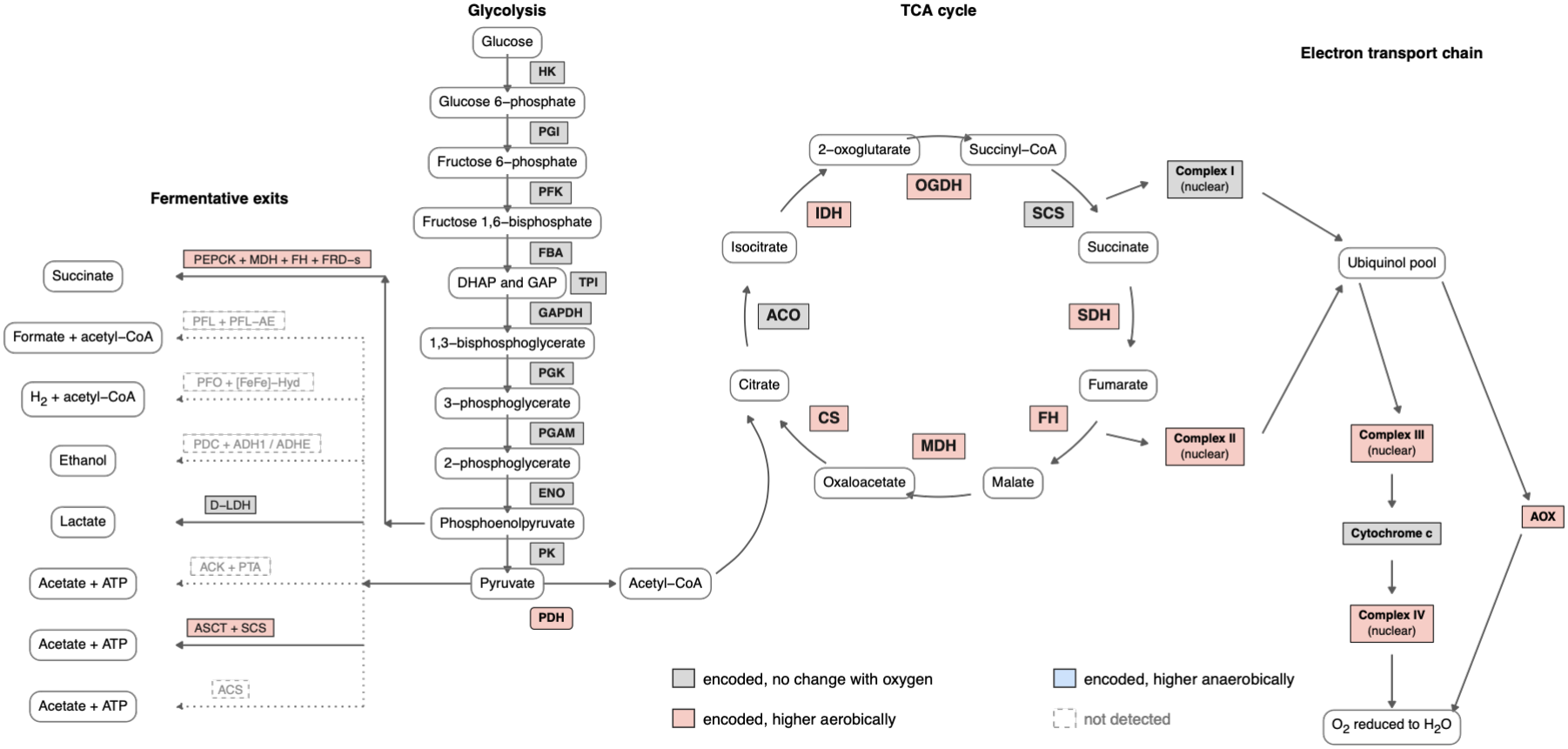
Central energy metabolism encoded and differentially expressed in *Blastocladia pringsheimii* YHK116. The scheme of energy metabolism pathways in the genome. Glycolysis as a ten-step ladder. The pyruvate branches to fermentative exits and the tricarboxylic acid cycle. Metabolites are drawn as rounded capsules and enzymes and pathways as square boxes. An enzyme that is not encoded in the genome is drawn with a dashed grey outline and a dashed arrow. Encoded enzymes are shaded by their transcriptional response to oxygen, grey when the change is not significant, red when expression is higher in ambient air, blue when higher anaerobically, at an adjusted p of 0.01, each step represented by its most abundantly expressed gene. In case of multiple-step reactions in fermentative exits, only the unique enzymes in the node were tested. Shading applies to enzymes and pathways only, not to metabolites. Only the nuclear components of cytochrome complexed were test for differential expression since the mitochondria-encoded genes are not well captured by poly-A enrichment during library preparation, while the full set of mitochondrial genes was confirmed to be present in the mitochondrial genome. Among the fermentative exits, reduction to lactate by D-LDH, acetate by ASCT, and succinate by FRD were encoded.

The *Blastocladia* mitochondrial genome assembled into a 51,262 bp circular DNA sequence carrying the full fungal complement of 14 protein-coding genes for oxidative phosphorylation and ATP synthesis (*atp6, atp8, atp9, cob, cox1–3, nad1–6, nad4L*), both rRNAs (*rns, rnl*), *rps3* and a complete tRNA set (Fig. 4). Across the phylum the mitochondrial genome varies about 3.5-fold in size, from 18.8 kb in *Co. lativittatus* to 66.7 kb in *S. milnesiophthora*. *Blastocladia* sits in the upper part of that range, at 51.3 kb with 11 introns and 25 tRNA copies. The mitochondrial cytochromes were complete in every Blastocladiomycota mitochondrial genome examined, except in *Co. lativittatus* where multiple genes in both complex I and IV were absent or pseudogenized. Beside complete loss and pseudogenization, we investigated whether the mitochondrial genes were under relaxed selection at all. *PAML* branch models gave no evidence of altered strength of purifying selection on *Blastocladia* mitochondrial genes across the species containing the full 14 mitochondrial genes in the phylum (Table S4). The two-ratio model offered no significant difference from the uniform ω model (2Δℓ = 3.06, P = 0.080), and the estimate in *B. pringsheimii* (ω = 0.054) was even lower than the background (ω = 0.063).

**Figure 4.**
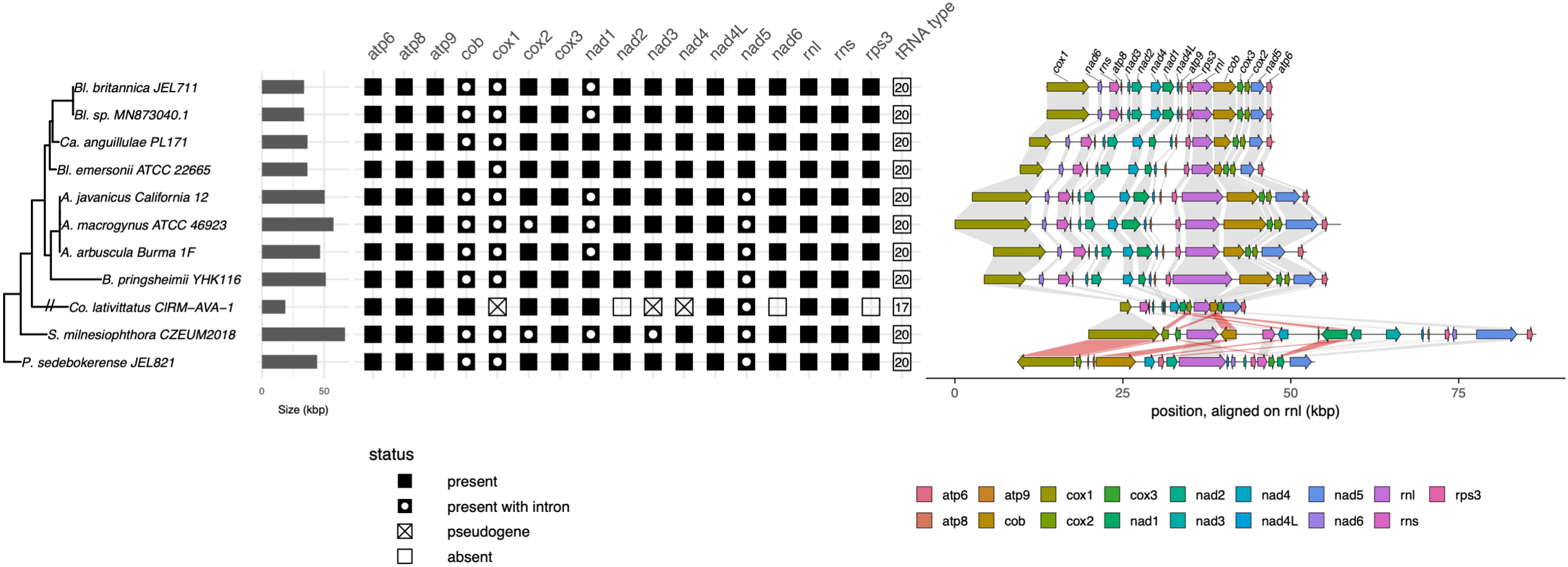
Mitochondrial gene content across Blastocladiomycota. A synteny map of the annotated genes of the available mitochondrial assembly in the phylum is shown on the right. The heatmap indicates the presence, intron content, and pseudogenization of mitochondrial genes, with mitochondrial genome size shown alongside. *atp6*, *atp8*, *atp9*, ATP synthase subunits 6, 8 and 9. *cob*, apocytochrome *b*. *cox1* to *cox3*, cytochrome *c* oxidase subunits 1 to 3. *nad1* to *nad6* and *nad4L*, NADH dehydrogenase subunits 1 to 6 and 4L. *rps3*, ribosomal protein S3. *rns* and *rnl*, small and large subunit ribosomal RNAs.

### Respiration is transcriptionally down-regulated under anaerobiosis, while lactate fermentation is constitutive

To test whether the respiratory apparatus is oxygen-responsive, we compared the transcriptome of thalli under anaerobic and aerobic conditions by RNA-seq. Four paired-end libraries yielded 51.1 to 85.4 M fragments each, of which 73.07 to 75.53% were assigned to the transcript reference used for genome annotation. Coverage and the consistency of the transcript reference were high within the treatment. 93.3% of transcripts was present in at least one library, 86.5% of transcripts reached TPM >= 1 in at least one library, and 75.1% reached TPM >= 1 in all four. Transcript composition was clustered by treatment (Fig. S10), and the two treatments were separated on PC1 which accounted for 95% of variance (Fig. S11). After filtering to transcripts with >= 10 counts in at least two libraries, 11,494 transcripts entered the differential test.

Enrichment was dominated by pathways of respiratory metabolism. Of the transcripts tested, 2,404 (20.9%) responded to the anaerobic treatment in the GasPak chamber at adjusted p < 0.01, with 1,338 up-regulated transcripts and 1,066 down-regulated transcripts. Enriched KEGG recovered processes in citrate cycle (27/41 genes, P = 1.86e-06), oxidative phosphorylation (41/88, P = 2.18e-05), and pyruvate metabolism (31/59, P = 2.12e-04) (Fig. 5, Table S5). The four most enriched GO biological processes were energy-coupled proton transport (KS = 2.7e-10), proton-motive-force-driven ATP synthesis (7.6e-10), acetyl-CoA biosynthesis from pyruvate (7.6e-06), and the TCA cycle (1.6e-05) (Table S6).

**Figure 5.**
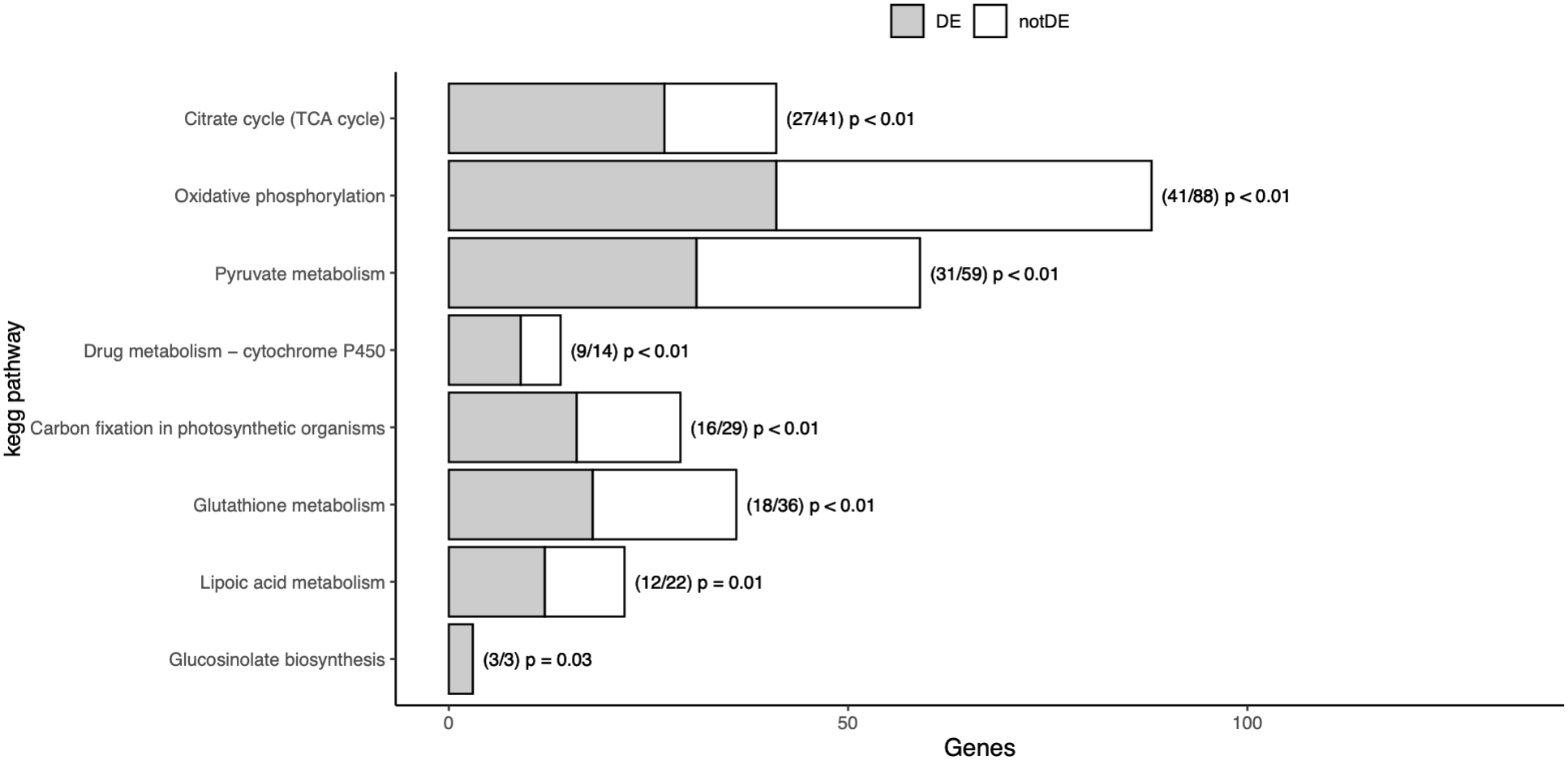
KEGG pathway enrichment in the anaerobic transcriptome. The eight most set-enriched KEGG metabolism pathways in responding to oxygen availability. Bars give the number of genes assigned to each pathway, shaded by whether they were differentially expressed at an adjusted p < 0.01. The total gene counts of the pathway and the set enrichment p value given alongside.

The oxidative phosphorylation arm of the energy metabolism pathway was predominantly down-regulated in the anaerobic condition (Fig. 3), a predicted response of a non-obligate fermenter with intact oxidative respiration switching off the pathway when deprived of oxygen. At the gene level, genes encoding enzymes in TCA cycle, Alternative Oxidase (AOX), and 11 of 14 nuclear cytochrome-associated genes showed decreased expression under the anaerobic condition (Table S7). The main fermentative exit behaved in a different way. The most dominantly transcribed D-lactate dehydrogenase was abundantly transcribed under both conditions (rank 136 of 12,887 by TPM in the 99th percentile) and showed no significant response to oxygen (log2FC=0.20, adjusted-P=0.15). The summed expression of all 10 D-lactate dehydrogenase in the genome was indifferent between aerobic and anaerobic conditions too (log2FC = 0.036, adjusted P = 0.82), suggesting the route to lactate was constitutive. The expression of glycolysis enzymes showed no response to oxygen either.

### The Blastocladia lactate route is present and conserved across the phylum, with no novel anaerobic route detected

We screened the Blastocladiomycota genomes for the enzymes of common eukaryotic anaerobic energy metabolism and concluded that no novel anaerobic pathway had evolved in *B. pringsheimii* compared to the aerobic relatives in the phylum (Fig. 2, Table S8). For the hydrogenosomal and the H_2_ production routes, we found no gene encoding [Fe-Fe]-hydrogenase (FeFe-Hyd) nor its maturases (HydE, HydF, HydG) across the phylum. Neither pyruvate:ferredoxin oxidoreductase (PFO), which is commonly coupled with hydrogenase, nor its variant NAD(P)H:ferredoxin oxidoreductase (PNO) was found. Malic enzyme (ME), the enzyme to directly interconvert pyruvate and malate independent of the TCA cycle, is present in most known anaerobic mitochondrial pathways since they often use malate as a core metabolite, but was completely absent from the phylum.

Acetate:succinate CoA-transferase (ASCT), membrane-bound fumarate reductase/succinate dehydrogenase (FRD/SDH), the propionate cycle, and rhodoquinone are the other key components to run malate dismutation. The propionate cycle, comprising methylmalonyl-CoA mutase (MCM), methylmalonyl-CoA epimerase (MCE) and propionyl-CoA carboxylase (PCC), was complete in seven genomes but absent in *Co. lativittatus* and *S. milnesiophthora*. Some organisms, such as *Hymenolepis microstoma* and *Ascaris suum*, use specialized paralogs of succinate dehydrogenase subunits of complex II (SDHA, SDHC, SDHD) that catalyze the reversed reaction, fumarate reductase, using rhodoquinone (RQ) instead of ubiquinone in the anaerobic stages (Otero et al. 2019). The only duplicated SDH in *Blastocladia* is the small anchor subunit (SDHD). However, its sister genus *Allomyces* also shows this duplication, and the duplicated SDHD is not unique across zoosporic fungi (Fig. S12). Rhodoquinone production is generally lacking in Fungi (Müller et al. 2012; Stairs et al. 2018) and the bacterial-derived rhodoquinone biosynthesis protein A (*rquA*) found facilitating anaerobic energy production in protists was not found in *B. pringsheimii* or other species.

Pyruvate:formate lyase (PFL) and its activating enzyme (PFL-AE), which are employed in hydrogenosomes of *Piromyces* and anaerobic mitochondria of *Chlamydomonas reinhardtii* as a new route to produce acetyl-CoA from pyruvate without generating unconsumable NADH in anaerobiosis, were present in *Ca. anguillulae*. This is the only signature of gaining a novel anaerobic pathway inside the phylum.

Phosphoenolpyruvate carboxykinase (PEPCK), malate dehydrogenase (MDH) and fumarase (FH), which produce and consume malate, were expanded in several lineages that have evolved anaerobic mitochondria to perform fumarate respiration. *B. pringsheimii* carried the highest number of PEPCK and MDH among the nine genomes. However, in combination with a high number of soluble FRD (7 copies vs 0-2 in other species), the capacity gained is likely cytosolic fermentation producing succinate as in *Piromyces*, but not the more energy-efficient fumarate respiration found in specialized anaerobic mitochondria.

Fermentation to lactate by D-lactate dehydrogenase (EC 1.1.1.28), the route measured biochemically in *Blastocladia* (Cantino 1949; Gleason and Gordon 1989), was conserved across every genome examined in the phylum. However, a 3-fold expansion of D-lactate dehydrogenase genes was present in *B. pringsheimii* when compared to any other members in the phylum (Fig. 2) and was the highest across zoosporic fungi (Fig. S12). The more common form of L-specific lactate dehydrogenase (EC 1.1.1.27) belonging to an unrelated protein family was detected in none of the genomes in the phylum. No novel fermentative pathway was gained in the phylum, and the diversity of fermentative pathways in the phylum is overall less diverse compared to other free-living fungi, including lacking the ethanol fermentation pathway (PDC, ADH1, and ADHE).

### Three ancestral eukaryotic traits separate Paraphysoderma from the Blastocladiomycetes

The potential to produce selenoproteins was detected in *P. sedebokerense* only. *t*RNA-Sec was found in that genome alone (Infernal score 80.9, E = 1.1e-16), and the finding was corroborated by the insertion machinery, since SelenoProfiles recovered four of its six components, SEPHS2, SecS, eEFsec and SBP2, with SEPHS2 predicted to carry a selenocysteine (Table S9). Neither *t*RNA-Sec nor insertion machinery was found in any other genome except *Ca. anguillulae*, which had a weak blast hit to PSTK at 16% identity over 48% of the query. Given this weak evidence and the absence of tRNA-Sec and every other component, it is unlikely that *Ca. anguillulae* can produce selenoproteins. Every Blastocladiomycetes genome encoded the elongation factor-like protein EFL in place of canonical eEF1A, while *P. sedebokerense* had the reverse arrangement. The cell cycle regulation genes had the same split between *P. sedebokerense* and other genomes. E2F and the retinoblastoma-like protein Rb controlled the G1 to S transition in the last eukaryotic common ancestor. Fungi later acquired the APSES-type SBF pathway near their origin. Thus, zoosporic fungi may carry either the ancestral or the derived pathway while Dikarya have lost E2F and exclusively use SBF (Medina et al. 2016). Of the nine genomes, only *P. sedebokerense* encodes E2F and Rb, and none of the Blastocladiomycetes genomes carries either. The derived SBF pathway, in contrast, is present throughout all genomes in Blastocladiomycota. The hybrid network described for other zoosporic fungi is therefore retained in *P. sedebokerense* and reduced to the derived pathway alone in the Blastocladiomycetes.

### Endogenous viral elements are prominent in Blastocladia but no replicating mycovirus was detected

Signatures of recent nucleocytoplasmic large DNA viruses (NCLDV) infection were detected in *B. pringsheimii* YHK116. *ViralRecall* (https://github.com/abdealijivaji/ViralRecall) identified Giant Endogenous Viral Elements (GEVEs) in five genomic regions spanning 474 kb in 5 contigs, including 5 major capsid proteins of the double jelly-roll type, 5 D5 primase-helicases, 3 A32-like packaging ATPases, 1 family B DNA polymerase and 1 homologue of the poxvirus VLTF3 late transcription factor (Fig. 6). The largest region occupying 250 kb of contig 15 carried all five core genes of NCLDV (Mönttinen et al. 2021) on its own. In that specific genomic region, the depth of Illumina reads was 232.7x, close to half of the genome average at 400.42x and contained low SNP density at 0.02 SNPs/kb in comparison to the genome average 15.26 SNPs/kb (Fig. 6C). In combination with lower GC content and low fungal gene density, the region is likely a recently integrated NCLDV in a hemizygous status. The annotated viral markers on contig 15 were transcriptionally silent, yielding < 0.01 TPM in any RNA-seq runs. Four of the five detected regions, including the largest one on contig 15, were classified as Imitervirales by *ViralRecall* and placed inside Mycodnaviridae (Myers et al. 2026) (Fig. S13). The other one on the smaller contig 105 was identified as Pandoravirales by *ViralRecall* but its A32 gene fell into the Mycodnaviridae clade too. The genome also carried an RNA-dependent RNA polymerase (*RdRp*) on contig 8, which is unrelated to NCLDV groups. The *RdRp* on contig 8 contained sequence identified as virus by *RdRpCATCH* (Karapliafis et al. 2026) and was placed to the basal group of Curvulaviridae (Fig. S14). It lies within a 642 kb contig among ordinary predicted genes, was transcribed at 0.93 to 1.46 TPM across the four transcript libraries, and showed no response to oxygen availability (log2FC = +0.10, adjusted P = 0.92).

**Figure 6.**
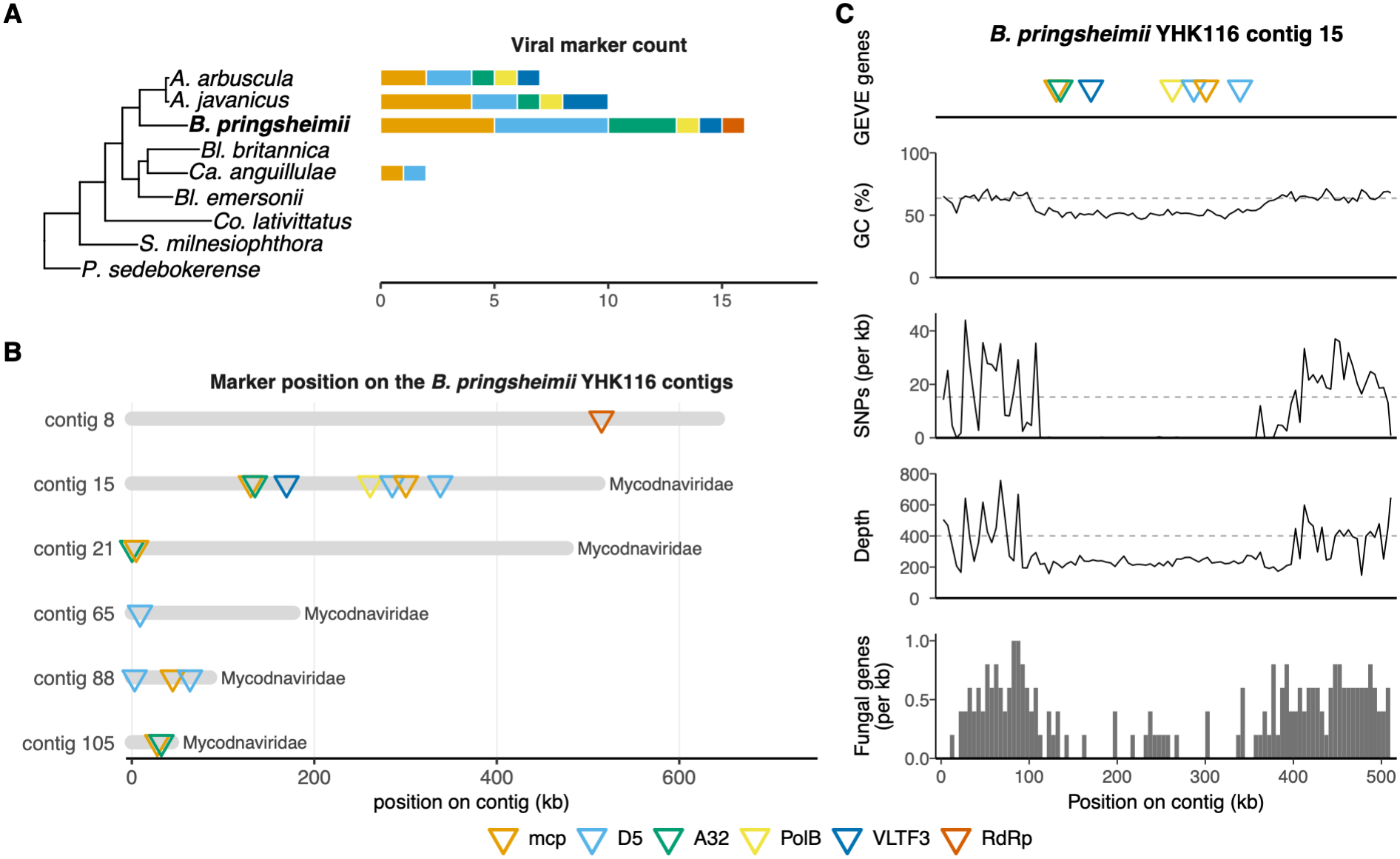
Endogenous viral elements across Blastocladiomycota. (A) Number of proteins in each genome carrying the five core proteins of nucleocytoplasmic large DNA viruses (NCLDV) and RNA-dependent RNA polymerase (*RdRp*), colored by the respective gene family and ordered by the species tree. (B) Position of every mapped viral marker on the contigs with a diagnostic hallmark captured in *ViralRecall*. (C) Close view of the GC content, SNPs density, read depth, and fungal gene density of contig 15 which contains the full set of core NCLDV genes. The dashed line indicates the genome-wide average of the perspective variables. The combination of the absence of SNPs and half the genome-average coverage suggests a hemizygous status of a recent virus integration. mcp, double jelly-roll major capsid protein. D5, D5-like primase-superfamily 3 helicase. A32, A32-like packaging ATPase. PolB, B-family DNA polymerase. VLTF3, poxvirus late transcription factor 3. RdRp, RNA-dependent RNA polymerase.

These viral elements are not a general feature of the phylum. When the same search was applied to the other genomes in the phylum, only two *Allomyces* genomes recovered the full 5 core gene set of NCLDV, belonging to Mycodnaviridae as in *B. pringsheimii*. The remaining six genomes only carry incomplete sets of 0-2 NCLDV hallmark genes. The *B. pringsheimii* genome is the only example in the phylum of a genome that also contains a viral *RdRp*.

To test for cytoplasm-replicating RNA mycoviruses, which would not appear in a genome assembly, we assembled 50.0 M read pairs evenly drawn from the four transcript libraries with *rnaviralSPAdes* (Meleshko et al. 2021), representing about a fifth of the 251 M available reads. The resulting 12,351 contigs of at least 500 bp were translated with codon table 1 (standard) and 4 (mold mitochondrial) and then screened by *RdRpCATCH*. Both codes returned the same 3 hits matching to more than one database (Table S10). All 3 transcripts matched to the *RdRp* sequence on contig 8 described above at 97 to 99% identity. No evidence indicates the presence of free-living cytoplasmic RNA mycoviruses.

## Discussion

### Blastocladia is not an obligate fermenter

We present the first genome for *Blastocladia*, the type genus of the Blastocladiomycota and a fungus known for nearly eighty years chiefly through its unusual physiology. The diploid genome fits the diploid-dominant life cycles of zoosporic fungi (Amses et al. 2022), although in *Blastocladia* the full life cycle including sexual reproduction has never been resolved (Bessey 1939; Blackwell 1940). The genome opens the genus to comparative genomics and to environmental sequencing at last, and it adds an extra layer of evidence to reconcile eighty years of physiological claims. An obligate fermenter specialized in anaerobic environments is expected to have degenerated function in mitochondrial electron transport chain and gain novel anaerobic machinery. The genome of *B. pringsheimii* shows neither. The aerobic route is complete at every step, indistinguishable from that of the aerobic relatives, and its expression is responsive to the presence of oxygen.

The genome sides with the more recent physiological studies, which had found aerobic capacities the founding work overlooked. Such work includes the minimal growth of *B. pringsheimii* on glycerol as the sole carbon source in ambient air but not without oxygen (Gleason and Gordon 1989), and the presence of cristate mitochondria (Gleason et al. 2002), both of which suggested at least minimal function of the oxidative pathway and agree with the regulatory flexibility seen in the genome. Many facultative anaerobes repress the expression of nucleus-encoded mitochondrial proteins, such as components of the electron transport chain and enzymes of the TCA cycle, during the fermentative growth, while the genes for it stay intact and are used to rebuild the machinery when glucose runs short (DeRisi et al. 1997; Hayashi 2023). The genome and transcriptome show that *Blastocladia* follows this pattern by keeping all the respiration genes and dynamically deploying them under regulation.

### Ancestral pathway amplified instead of gaining new pathway

Physiology and genomics reconcile on a second point, that *Blastocladia* ferments constitutively and respires facultatively. In culture, 85 to 88% of glucose carbon was recovered as lactate under air and under nitrogen alike (Cantino 1949; Emerson and Natvig 1981b), and we found the D-specific lactate dehydrogenase exactly as described in the studies being abundantly and indifferently transcribed in response to oxygen. Absence of the ethanol fermentation pathway in the genome also confirmed the observation of no ethanol produced in culture (Gleason and Gordon 1989). The same observations made at the product level are now attested at the level of transcriptome and genome. The contrasting example of lactate production occurs in another species in the phylum, *Bl. emersonii*, whose TCA cycle was similarly repressed under anaerobic condition but the lactate dehydrogenase together with the glycolytic enzymes were strongly induced under hypoxia (Camilo and Gomes 2010), highlighting the unusual regulation of constitutive lactate fermentation in *Blastocladia* as it has been described.

*Blastocladia* amplified the capacity of an ancestral fermentative pathway rather than gaining new pathways, since every genome examined in the phylum already encodes D-lactate dehydrogenase. The D-lactate dehydrogenases in its aerobic relatives were proven functional that the enzyme activity has been measured in *Allomyces* and *Blastocladiella* (Purohit and Turian 1972; Rivedal and Sanner 1978). What sets *Blastocladia* apart is the quantitative and constitutive expression, i.e., the regulation of the pathway. The amplification reflects on the gene content in the genome, where the expansion of D-lactate dehydrogenase copies concurs this specialization and may add to the efficiency of lactate fermentation.

Fermenting in the presence of oxygen is less efficient in ATP production than through oxidative phosphorylation. A possible explanation for *Blastocladia*’s persistent fermentation fits the same reasons proposed for Crabtree-positive yeasts that convert sugar to ethanol even when fully aerated. It was argued that it is not a failure to respire but a competitive strategy that brings two advantages (Pfeiffer et al. 2001; Piškur et al. 2006; Dashko et al. 2014; Pfeiffer and Morley 2014). The first advantage is the rate. A strengthened glycolytic flow consumes a transient sugar supply faster than a respiring competitor can, so the sugar is claimed rather than shared, and the compromised yield per molecule is repaid by the number of molecules secured (Pfeiffer et al. 2001). The second advantage is the excreted fermentative product. Ethanol accumulation suppresses the bacteria and fungi that cannot tolerate it, so the niche becomes exclusive to the yeast, where the excreted product is itself adaptive (Piškur et al. 2006). It was further hypothesized that the sequence of evolution to degrade sugar rapidly to ethanol was built first during the exploration of anaerobic niches, proved advantageous in competition as a side effect, and was only later recruited as a tool under aerobic conditions (Dashko et al. 2014; Pfeiffer and Morley 2014). *Blastocladia* similarly colonizes sugar-rich fruit in competition with bacteria and other molds, possesses the ability to acidify its surroundings with the fermentation product lactate, and itself shows a tolerance to the product with a growth optimal at the lower pH (Emerson and Cantino 1948; Cantino 1949). Therefore, turning sugar to acid quickly likely grants the same advantage as ethanol fermentation does in Crabtree-positive yeasts. On this view, this trait in stagnant water is adaptive and ecological, framing the same trend of strong fermentation capacity found in *Aqualinderella fermentans* and *Rhipidium* as a case of convergent evolution (Emerson and Weston 1967; Held et al. 1969; Emerson and Natvig 1981a). Future studies on the genomics and transcriptomics of those species would allow direct assessment on whether they have undergone the same genomic changes and adaptation in response to the same habitats.

### Endogenous viral elements

The *Blastocladia* genome adds new evidence of active and ongoing viral infection common in zoosporic fungi. The contig carrying the complete NCLDV core genes shows no polymorphism and half the genome-wide read depth, indicating a recent hemizygous integration instead of an ancestral endogenization fixed in the lineage, since an element inherited from the ancestor of the phylum would be fixed on both haplotypes. We show here that within the phylum, the NCLDV elements concentrate in the clade of *Blastocladia* and *Allomyces*. A persistent association between giant viruses and this group has recently been reported for the newly described Mycodnaviridae, whose capsid gene was amplified by PCR from 30 of 58 *Allomyces* isolates (Myers et al. 2026). The abundance of viral infection in *Blastocladia* and *Allomyces* consequently makes them a suitable source for the study of viruses of fungi. Both genera grow in axenic culture and can be propagated from single zoospores. The unfixed recent integration reported here is very similar to the integrated hemizygous Mycodnaviridae inserted into *Allomyces javanicus* Cali12 and *Allomyces arbusculus* Burma1F (Myers et al. 2026). Current work is underway to understand when the viral genes are expressed and when the virus produces infectious particles. As it stands, the Mycodnaviridae with large viral genomes may enhance host fitness under certain circumstances as observed for giant viruses of choanoflagellates (Needham et al. 2019).

### The fungal BUSCO set underestimates completeness in Blastocladiomycota

BUSCO completeness with *fungi_odb12* is low across Blastocladiomycota, and low scores of this kind are routinely read as verdicts on assembly or annotation quality. As more genomes are available in the phylum, the pattern of lineage-specific loss rather than poor sequencing and assembly quality starts to emerge. We provided evidence that the low BUSCO completeness reflects bias in the reference marker set, where some markers are consistently missing in this lineage more often than by chance. BUSCO markers are defined as genes found in single copy in more than 90% of the species sampled for a clade (Simão et al. 2015), and the fungal set is drawn from the fungi that have been sequenced, which are overwhelmingly Dikarya. A gene can therefore qualify as near-universal in fungi while being absent from an entire non-Dikarya phylum, so the lineages far from the more sampled Dikarya clade may return more missing markers despite being high quality as having been noted for non-Dikarya fungi (Amses et al. 2022; Ettinger et al. 2023). We therefore recommend reporting completeness in Blastocladiomycota both raw and with the phylum-wide absences removed to judge future assemblies in the phylum.

### Conclusion

This study contributes to the understanding of the genome evolution of eukaryotes in anaerobic environments and adaptation to stagnant water. The results confirmed *B. pringsheimii* is a facultative aerobe with constitutive lactate fermentation and retains intact aerobic respiration capacity, rather than an obligate fermenter. In addition, instead of developing novel anaerobic pathways and acquiring enzymes by horizontal gene transfer, the genome of *B. pringsheimii* points to a different route. The lactate pathway present throughout the phylum has been expanded and placed under constitutive expression. *Blastocladia* likely ferments not because it cannot respire, but because rapid fermentation grants competitive advantage on sugar-rich substrates just as aerobic fermentation pays for Crabtree-positive yeasts. This example in *B. pringsheimii* opens a new model of genomic adaptation in stagnant water molds to be tested on other species.

## Materials and methods

### Strain isolation, DNA extraction and sequencing

Strain *B. pringsheimii* YHK116 (Fig. 1) was isolated from a forested pond in Ann Arbor, Michigan, by baiting with fresh cherry tomatoes using the method of Emerson and Cantino (1948). Zoospores from fresh thalli were transferred to GY5 agar plates (Emerson 1958) containing the antibiotics penicillin G and streptomycin at 200 µg/ml each. After germination, a small plug of agar was transferred to GY5 medium and titrated with NaOH when the bromocresol purple indicator turned yellow. The obtained strain was archived in the Collection of Zoosporic Eufungi at the University of Michigan (CZEUM). Fresh thalli were collected by centrifuging the liquid medium at 5,000 g for 10 min in 1.5 ml tubes. High-molecular-weight DNA was extracted with a CTAB-based protocol (Nguyen et al. 2013) and sequenced on two Oxford Nanopore runs using R10.4.1 flow cells with V14 chemistry (Oxford Nanopore Technologies, Oxford, UK). The first was a MinION run multiplexed with the SQK-NBD114-24 kit, from which the barcode yielded 2.10 Gb of sequence from 796,133 reads. The second was a Flongle run prepared with the SQK-LSK114 ligation kit, yielding 0.21 Gb from 32,004 reads. Both were basecalled with *dorado* (https://github.com/nanoporetech/dorado) using the simplex model dna_r10.4.1_e8.2_400bps_sup@v4.2.0. Illumina libraries were prepared with the Nextera XT DNA Library Preparation Kit combined with Illumina DNA/RNA UD Indexes (Illumina, San Diego, USA) and sequenced on a NovaSeq X Plus flow cell in 150 bp paired-end mode at the University of Michigan Advanced Genomics Core. Illumina reads were trimmed using *cutadapt* (Martin 2011) to remove Illumina adaptors and 3’ ends below Q15, and filtered to a minimum length of 50 bp.

The sequence of small subunit (SSU) was amplified with the *Blastocladia*-specific primer blastoSSU1 (5’-GCCCTATCAACTGTCGATGG-3’) paired with NS6 (White et al. 1990). Reactions used GoTaq Green Master Mix (Promega, Madison, USA) in 10 µl, with 0.5 µM of each primer and 1 µl template, and were cycled at 95°C for 5 min, then 35 cycles of 95°C for 1 min, 52°C for 1 min and 72°C for 1 min, and a final extension at 72°C for 5 min. Products were checked on 1% agarose in 1X TAE and Sanger sequenced in both directions by Genewiz (Azenta Life Sciences, South Plainfield, USA). The resultant SSU sequence was deposited in GenBank under accession number QB282645. The rDNA phylogeny was inferred using MAFFT alignments in auto mode (Katoh and Standley 2013) and IQ-Tree2 (Minh et al. 2020) with sequences in previous phylogenetic studies (Porter et al. 2011; Seto et al. 2023 July 24) as listed in Table S11.

### RNA-seq

The transcriptome of the culture was compared under anaerobic and aerobic conditions, with two biological replicates per condition. A fresh thallus was inoculated into GY5 medium in Corning Costar 6-well plates (Corning Incorporated, New York, USA) and allowed to release zoospores. The same zoospores source was used to inoculate the aerobic plate and anaerobic plate, each containing 7 ml GY5 and 20 µl of spore suspension. Anaerobic cultures were incubated with a BD GasPak EZ anaerobe container system sachet (Becton Dickinson, Sparks, USA) and aerobic cultures under ambient air on the bench. Cultures were harvested about 48 h after inoculation when the bromocresol purple indicator first turned yellow. RNAlater (Thermo Fisher Scientific, Waltham, USA) was added immediately on opening, thalli were pelleted at 14,000 g for 3 min, the supernatant discarded, and the pellet stored in 50 µl RNAlater at -20°C.

RNA was extracted using the RNeasy Mini Kit (Qiagen, Hilden, Germany), resuspending the thallus pellet in 100 µl RLT buffer, grinding with a pestle, adding a further 150 µl RLT and an equal volume of ethanol following the manufacturer’s protocol. Extracts were treated with DNase I in a 20 µl reaction for 15 min at room temperature and purified with the GeneJET RNA Cleanup and Concentration Micro Kit (Thermo Fisher Scientific, Waltham, MA), eluted in 30 µl water. Unstranded paired-end libraries were sequenced on a NovaSeq X Plus flow cell in 150 bp paired-end mode at the University of Michigan Advanced Genomics Core. Reads were trimmed the same way as for DNA sequence with *cutadapt* (-q 15 -m 50) against the Illumina adapters.

### Genome assembly, deduplication, polishing, gene prediction

Nanopore reads from both runs were combined and assembled using *canu* with expected genome size set to 30 Mb (genomeSize=30m) (Koren et al. 2017). The canu assembly was then polished with the same reads using *medaka* under default settings (https://github.com/nanoporetech/medaka), deduplicated with *purge_dups* (Guan et al. 2020), and polished again with the trimmed Illumina reads using *NextPolish* (Hu et al. 2020) in the best mode. The polished assembly was screened for contamination using *BlobToolKit* (Challis et al. 2020). Taxonomic evidence was gathered from *DIAMOND blastx* against the UniProt reference proteomes and *megablast* against the NCBI nt database as recommended in the manual. The final assembly was sorted and soft-masked using *funannotate* v1.8.13 (Palmer and Stajich 2020), and genes were predicted using the same package guided by the RNA-seq libraries subsampled to 20 M read pairs.

### Ploidy and heterozygosity

Ploidy was estimated from the k-mer spectrum of trimmed Illumina reads. A k-mer count histogram at k = 21 was built using *KMC* (Kokot et al. 2017) and fitted using *GenomeScope 2.0* (Ranallo-Benavidez et al. 2020). A k = 31 k-mer table was built from the same Illumina reads using FastK (https://github.com/thegenemyers/FASTK) and analyzed using *smudgeplot* at a lower bound 75 (smudgeplot hetmers -L 75) (Ranallo-Benavidez et al. 2020). Trimmed Illumina reads were mapped to the final assembly using *bwa mem* (Li and Durbin 2009) and downsampled to 100x coverage before SNP calling. Variants were called using *GATK HaplotypeCaller* (-ploidy 2 -ERC GVCF) followed by *GenotypeGVCFs*, then hard filtered on QD < 2.0 || *FS* > 60.0 || MQ < 40.0 || MQRankSum < -12.5 || ReadPosRankSum < -8.0 as recommended by the developer and restricted to biallelic SNPs.

### Differential expression and enrichment

Trimmed transcriptome reads were quantified against the *funannotate* transcript assembly using *salmon* 1.10.3 (-l IU --gcBias --validateMappings) (Patro et al. 2017). Counts were imported using *tximport* at the transcript level (Soneson et al. 2015) and then the differential expression between conditions was tested using *DESeq2* (Love et al. 2014). Only transcripts with at least 10 counts in at least two libraries were retained. Fold changes and its significance were calculated using the *lfcShrink()* function. Gene Ontology set enrichment was calculated using *topGO* (Alexa et al. 2006) with the weight01 algorithm and a Kolmogorov-Smirnov statistic. The KEGG set enrichment was tested using *goseq* (Young et al. 2010), which corrects for transcript-length with the *nullp*() function and computes p-values from the Wallenius approximation.

### Comparison genomes, orthology and species tree

Published Blastocladiomycota genome assemblies and proteomes were acquired from NCBI (Table S3). The genome of *Allomyces macrogynus* ATCC 38327 was excluded from further analysis because it appeared to be a diploid assembly containing 63.4% duplicated BUSCOs. Two Dikarya genomes, *Neurospora crassa* and *Armillaria ostoyae*, were included as the outgroups for the phylogenetic inference. Orthogroups were inferred using *OrthoFinder*2 (Emms and Kelly 2019) under default settings, which placed 106,373 of 124,140 proteins into 13,473 orthogroups from the 9 Blastocladiomycota genomes and 2 Dikarya genomes, and generated 701 strict single-copy orthogroups for phylogenetic inference. The amino acid sequences of the single-copy orthogroups were individually aligned using *MAFFT*, concatenated as a supermatrix, and fed to *IQ-TREE 2* for maximum-likelihood phylogeny inference under default settings and 1000 ultrafast bootstrap replicates. Genome completeness was assessed using *BUSCO* 6.0.0 in the contig mode against *fungi_odb12* (Tegenfeldt et al. 2025). To test whether the missing BUSCO markers reflect incomplete genome assembly or shared loss, marker labels were randomized within genomes over 200 permutations to keep the same completeness of each genome but a random loss across loci to compare the observed frequency of missing specific markers in multiple genomes versus the permutated null.

Functional annotations were assigned from the protein sequences associated with each genome using *InterProScan* (Jones et al. 2014) and *eggNOG-mapper* (Cantalapiedra et al. 2021) to obtain the InterPro, KEGG, GO, EC, and PFAM identifiers for each protein. CAZymes were annotated with the same protein sequences using *dbCAN3* in protein mode (Zheng et al. 2023) under the default settings. A repeat library was built with *RepeatModeler2* (Flynn et al. 2020) across all Blastocladiomycota genomes and then applied to mask each genome using *RepeatMasker* 4.2.1, both under default settings.

### Mitochondrial genome and selection

The mitochondrial genome of *B. pringsheimii* YHK116 was assembled from corrected reads from *canu* using *flye* (Kolmogorov et al. 2019) with corrected nanopore read preset (--nano-cor). The mitochondrial contig was identified by searching the mitochondrial proteins of *Allomyces* sp. ATCC 46923 (GenBank U41288.1) against the genome assembly using *BLAT* (-t=dnax -q=prot) (Kent 2002). Mitochondrial genomes for the comparison set were taken from GenBank when a complete sequence was already published or otherwise assembled from short reads downloaded from the SRA or from JGI (Table S12). Reads were trimmed using *AAFTF trim* (-ml 50) and assembled using *AAFTF mito* (Jonathan M. Palmer and Jason E. Stajich 2026) seeded on the *Allomyces macrogynus* ATCC 46923 mitogenome (U41288.1). The parameters implemented in *AAFTF* failed to assemble a complete mitochondrial genome of *Bl. emersonii* ATCC 22665, so its reads were instead subsampled to 1% and assembled with *NOVOPlasty* (Dierckxsens et al. 2016 Oct 24) seeded on the *Blastocladiella* sp. mitogenome (MN873040.1). Assemblies were annotated with the specialized mitochondrial annotation tool for fungi using *MFannot* (Lang et al. 2023).

Selection on mitochondrial protein-coding genes was tested using *PAML* (Yang 2007) codeml branch models, comparing a two-ratio model with a foreground *Blastocladia* branch ω against a uniform ω model by likelihood ratio test on the phylogeny inferred using IQ-TREE 2 from the concatenated alignment using prank in codon mode (Loytynoja 2014).

### Energy metabolism

We investigated canonical energy metabolism genes in eukaryotes and the critical genes for alternative anaerobic pathways established across eukaryotic lineages (Müller et al. 2012; Stairs et al. 2015). Presence of the markers was taken from InterProScan signatures, KEGG orthologues, and EC numbers as defined in Table S13. Each rule named the diagnostic annotation of an enzyme from identifiers of databases. Where a single entry did not separate an enzyme from its homologs, the rule also listed entries that excluded proteins with that annotation. Since RquA lacked an InterPro identifier, its NCBIfam model (NF038261) was instead searched with HMMER (Eddy 2011) against all proteomes. The annotation of mitochondrion-encoded genes followed the above mitochondrial annotation.

### Elongation factor, selenocysteine and cell cycle regulators

Because EFL and canonical eEF1A are homologous without a diagnostic domain, the two were separated phylogenetically. Every protein of each proteome was searched with blastp (Altschul et al. 1990) against twelve reference sequences of EFL from diatoms and radiolarians and three canonical eEF1A from *Saccharomyces cerevisiae*, *Homo sapiens* and *Dictyostelium discoideum* (Table S14). The full list of proteins matching (E<1e^-5^) to any reference was aligned to the reference sequences using MAFFT to infer a gene tree using FastTree (Price et al. 2010). Each candidate was called EFL or eEF1A by its placement relative to the two reference clades.

tRNA-Sec was searched using Secmarker 0.4 (Santesmasses et al. 2017), which scans a genome with tRNA-Sec covariance models using *Infernal*. The remainder of the pathway was searched using *SelenoProfiles* (Mariotti and Guigó 2010).

Two alternative regulatory systems in the fungal tree of life controlling the G1-to-S transition, the ancestral eukaryotic E2F-Rb pathway and the derived fungal SBF-Whi5 pathway, were screened in the genomes. Their four components were identified from InterProScan assignments, where E2F was represented by IPR003316, Rb by IPR002719, the SBF by combination of IPR018004 and IPR036887, and Whi5 by IPR013734 as listed in Table S13.

### Viral elements and mycovirus screen

Giant Endogenous Viral Elements (GEVEs) in genomes were identified using ViralRecall (https://github.com/abdealijivaji/ViralRecall) for the presence of nucleocytoplasmic large DNA viruses (NCLDV), which predicts genes using pyrodigal and searches them using pyHMMer against the GVOG HMM database (Aylward et al. 2021). Only viral genes in the positive regions carrying the diagnostic viral hallmark genes from the tool and with confirmed classification were included in the analysis. Each protein of GEVEs was placed on the mycovirus phylogeny (Myers et al. 2026) by adding the sequences to the published alignment using *mafft --add –keeplength* and placed using Evolutionary Placement Algorithm (EPA-ng) (Barbera et al. 2019) on the published phylogeny whose branch lengths were re-optimizing using RAxML-ng (Kozlov et al. 2019) with the same model as EPA-ng.

Replicating RNA viruses in *B. pringsheimii* YHK116 were searched by assembling the RNA-seq libraries using rnaviralSPAdes (Meleshko et al. 2021) and screening assembled transcripts using *RdRpCATCH* (Karapliafis et al. 2026) against its eight RNA-dependent RNA polymerase (*RdRp*) profile databases. The transcripts were translated with codon table 4 (mold mitochondrial) in addition to table 1 (standard) to capture mitoviruses. A transcript was counted as a positive only when recovered by more than one *RdRp* databases with the default thresholds. The candidate transcripts were mapped back to the nuclear genome contigs using *tblastn* to verify whether they were transcribed from the genome. In addition, we used the same method to screen the *pyrodigal* (Larralde 2022)predicted proteins on the genome contigs to find signs of integrated *RdRp*. The protein sequences of the discovered *RdRp* were aligned to the reference alignment and placed to the RiboV1.4 global *RdRp* tree (Neri et al. 2022) as for GEVEs to confirm the classification.

## Acknowledgment

We thank Don Natvig for comments on the manuscript and helpful discussions. We thank Eva Schwarz and Michelle Orozco-Quime for exploring the collection sites of *Blastocladia* in Michigan. We thank Alison Harrington for managing and transferring the culture to CZEUM. Financial support for this work was provided through National Science Foundation Grants DEB 2403677 to TYJ. TYJ is a fellow of the Canadian Institute for Advanced Research program Fungal Kingdom: Threats and Opportunities. Claude Opus 5.5 (Anthropic; accessed 2026) was used for assistance in coding and language editing, and the authors take full responsibility for the study design, scientific interpretation and content of this article.

## Data Availability

The next generation sequence data was deposited under BioProject PRJNA1556269, including Nanopore reads (SRR41543839), Illumina reads (SRR41543838), Genome assembly (JCGPXC000000000), RNAseq in aerobic condition (SAMN65927917 and SAMN65927918) and anaerobic condition (SAMN65927919 and SAMN65927920). The SSU sequence was deposited in GenBank under accession QB282645. The sequence alignments and code for analyses and plotting were deposited at https://github.com/KeFungi/BlastocladiaGenome (https://doi.org/10.5281/zenodo.24987174).

---

**Figure S1.**
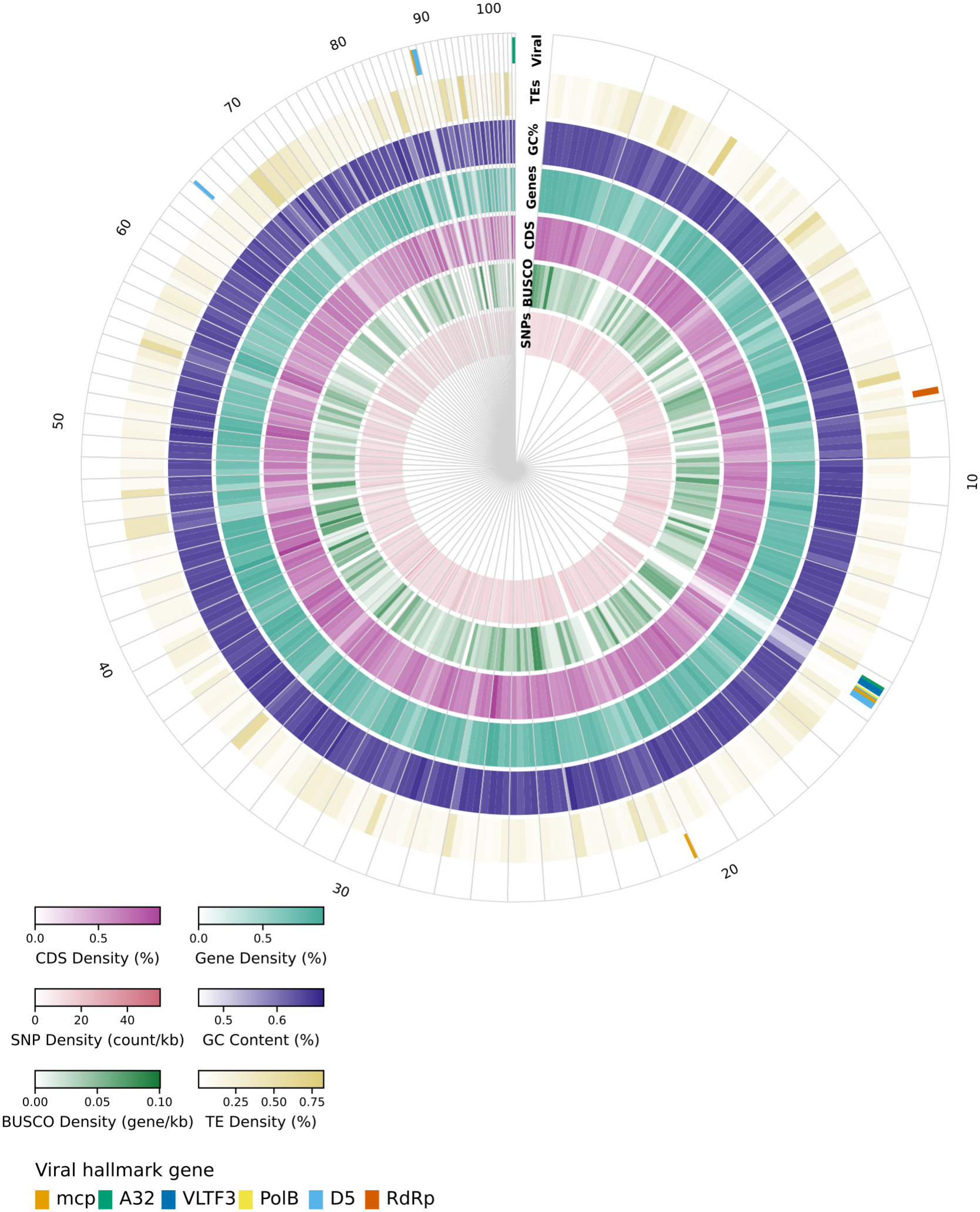
Genomic landscape of *Blastocladia pringsheimii* YHK116. Features scored in 100 kb windows across the 105 contigs of at least 40 kb, which together account for 98.3% of the assembly. Rings from the center outwards show SNP density (variants per kb, 10 kb windows), BUSCO marker density, CDS density, gene density, GC content and repeat density, each shaded on its own scale as given in the legends below the plot. The outermost ring marks the 16 viral hallmark gene loci that fall on these contigs, colored by marker. Tick marks on that ring span a fixed 39 kb either side of each locus and do not represent gene length. Contigs are numbered by size, with every tenth labelled. SNP, single nucleotide polymorphism. BUSCO, Benchmarking Universal Single-Copy Orthologs. CDS, coding sequence. GC, guanine and cytosine. mcp, double jelly-roll major capsid protein. D5, D5-like primase-helicase. A32, A32-like packaging ATPase. PolB, family B DNA polymerase. VLTF3, poxvirus very late transcription factor 3. RdRp, RNA-dependent RNA polymerase.

**Figure S2.**
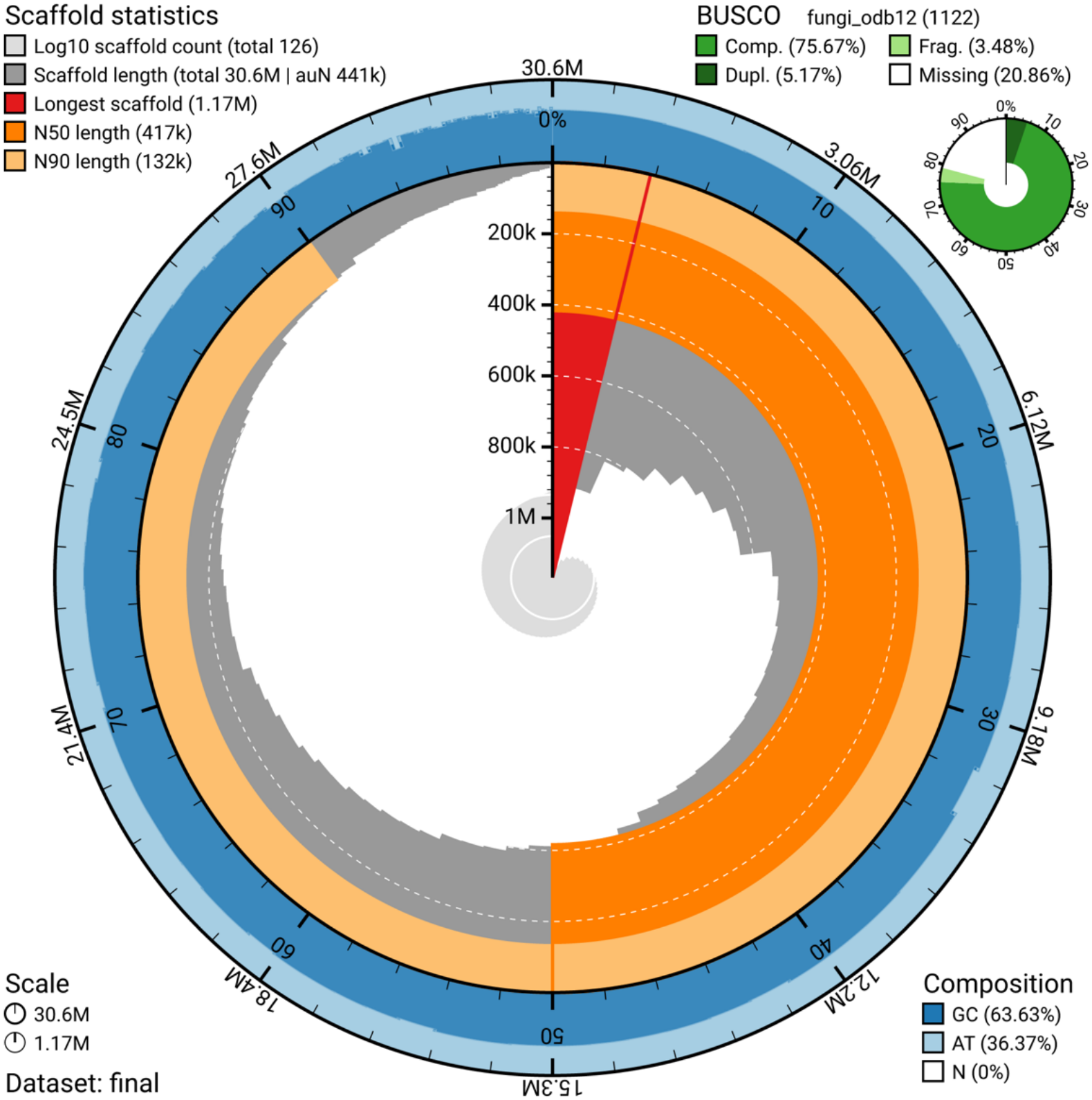
Snail plot of the *Blastocladia pringsheimii* YHK116 nuclear genome. The snail plot provides an overview of assembly metrics and BUSCO gene completeness. The circumference represents the length of the whole genome sequence, 30.6 Mb, and the main plot is divided into 1,000 bins around the circumference. Scaffolds are arranged clockwise from longest to shortest and are depicted in dark grey, with the longest scaffold of 1.17 Mb shown in red. Orange and pale orange arcs mark the N50 of 417 kb and the N90 of 132 kb, and the pale grey inner spiral gives the log10 scaffold count, 126 in total, with an auN of 441 kb. The outermost tracks show the distribution of GC and AT across the bins in dark and light blue, at 63.63% and 36.37%, with no ambiguous bases. The inset summarizes BUSCO completeness against the fungi_odb12 reference set of 1,122 markers: 75.67% complete, 5.17% complete and duplicated, 3.48% fragmented and 20.86% missing.

**Figure S3.**
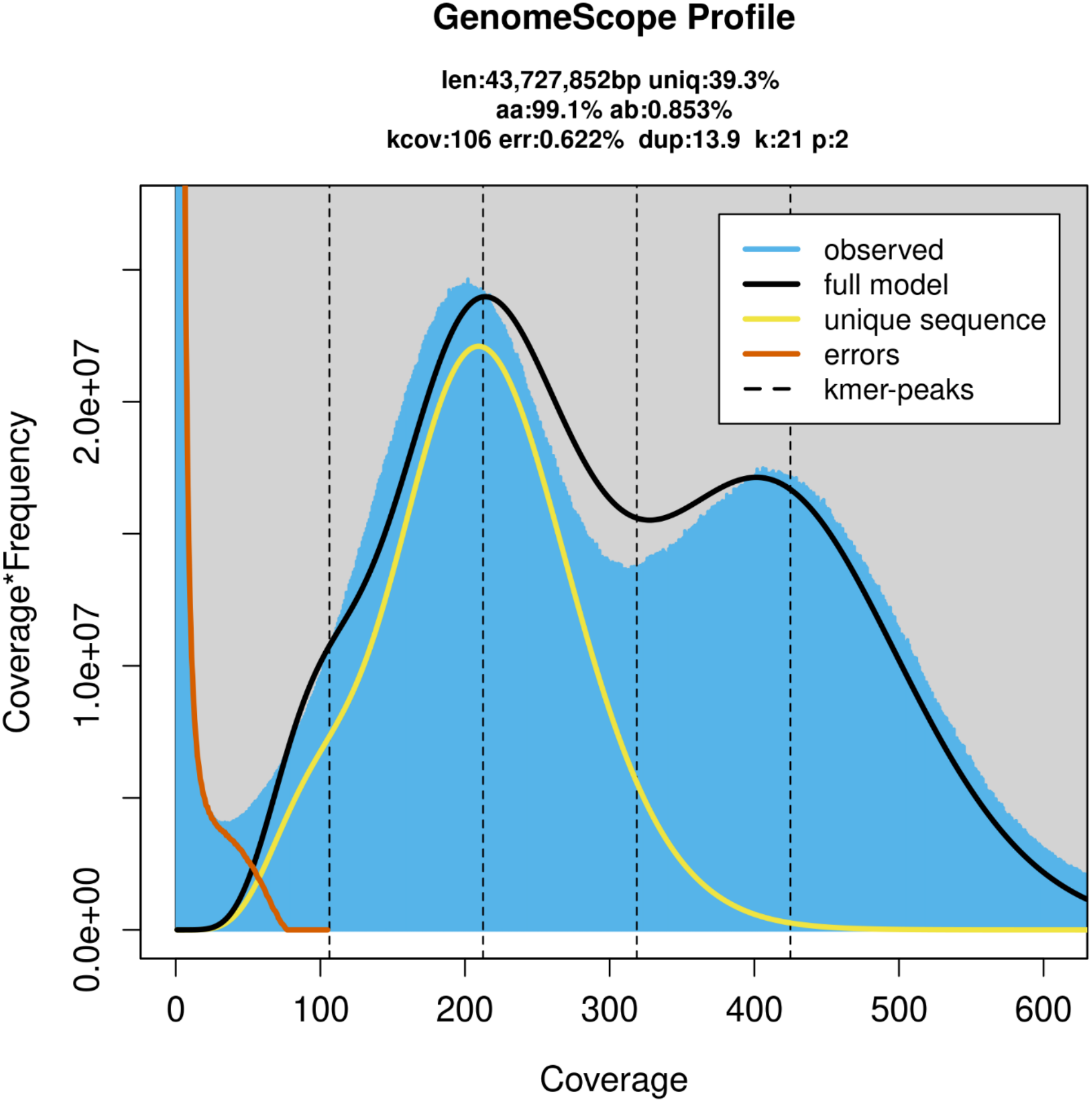
GenomeScope k-mer profile of *Blastocladia pringsheimii* YHK116. Illumina k-mer spectrum at k = 21 with the fitted model, returning a diploid solution with 0.85% heterozygosity and a diploid length estimate of 43.7 Mb.

**Figure S4.**
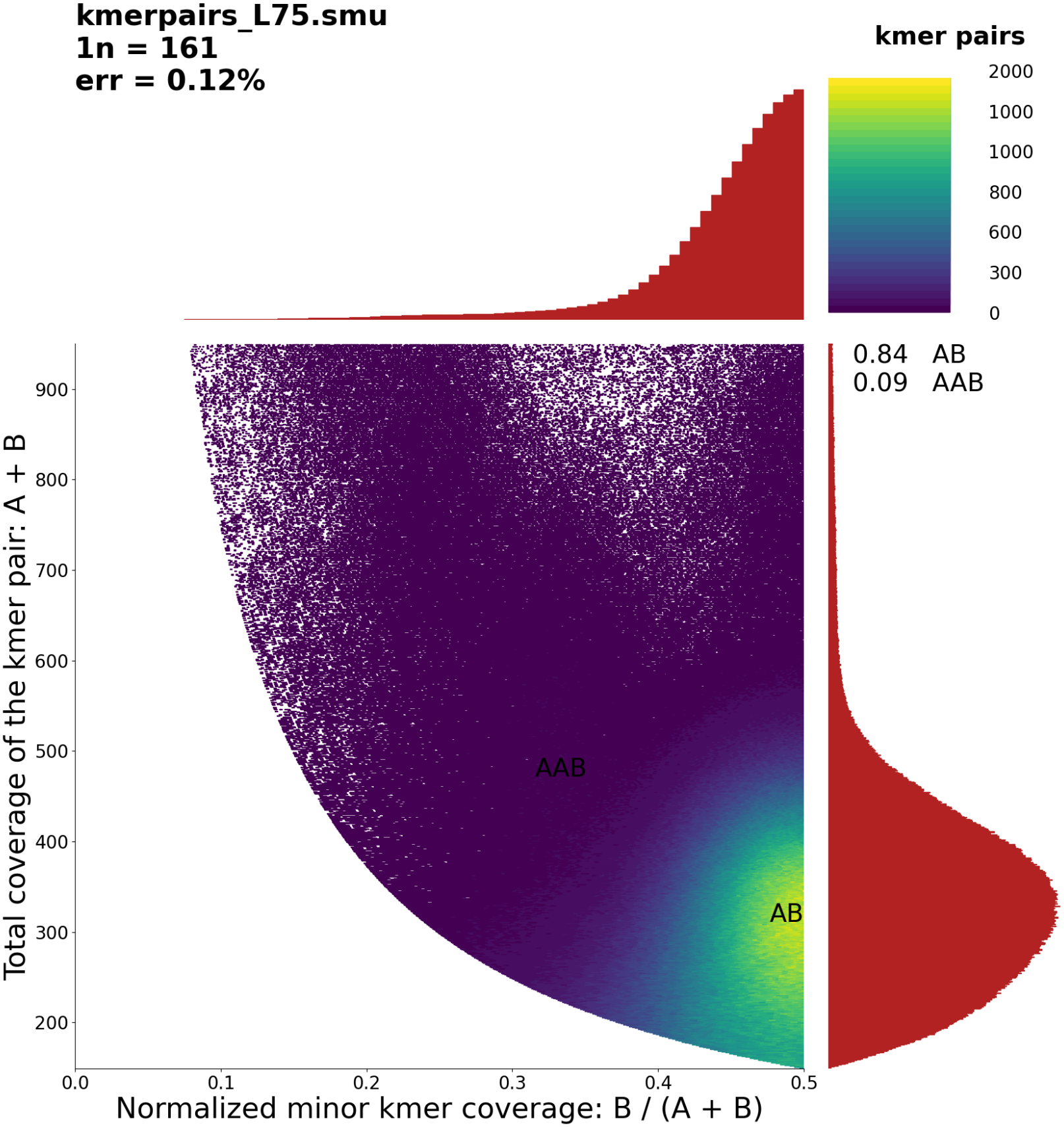
Smudgeplot of Illumina k-mer pairs from Blastocladia pringsheimii YHK116. Heterozygous k-mer pairs (3,629,006) extracted with smudgeplot hetmers (L = 75) from a FastK k = 31 k-mer table of trimmed Illumina reads. Each bin holds pairs of heterozygous k-mers plotted by the fraction of the pair B/(A+B) against the coverage of the pair A+B. Color gives the number of pairs per bin. A single smudge of relative smudge sizes 0.84 dominates at B/(A+B) = 0.5 and A+B = 320, representing the expected position for AB (heterozygous) genotypes of a diploid genome with a haploid coverage at 161x.

**Figure S5.**
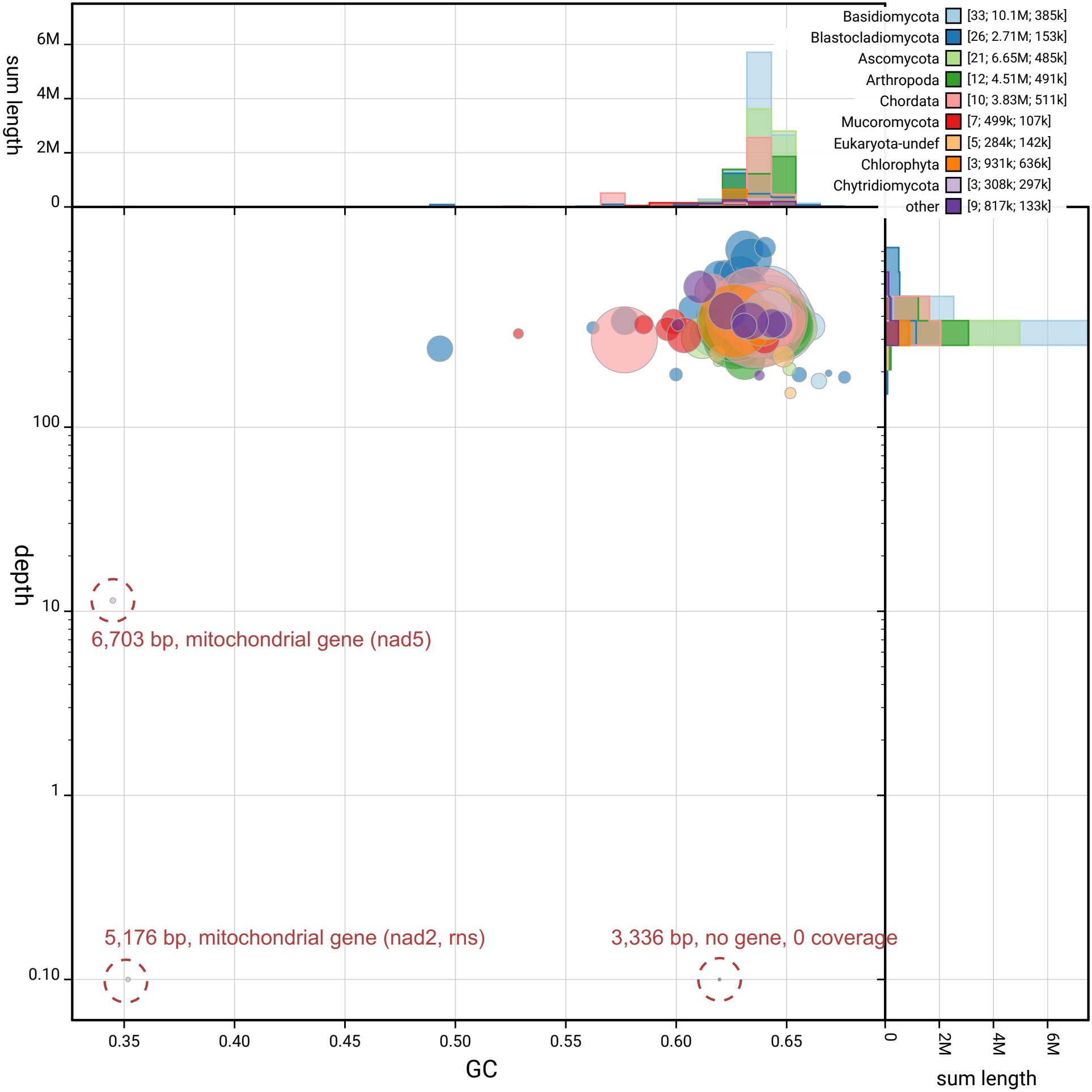
Blob plot of the *Blastocladia pringsheimii* YHK116 assembly before decontamination. sum length Each circle is one contig after Illumina read polishing, placed by GC proportion on the x axis and Illumina read depth on the y axis, with circle area proportional to contig length and color giving the phylum assigned by the *megablast* searches against nt and *DIAMOND blastx* searches against UniProt. Three contigs fall away from the main cloud and were removed to give the final assembly. The contig at GC 0.62 with no Illumina coverage carries no predicted gene. The two contigs at GC 0.35, of 5,176 bp and 6,703 bp, are fragments of mitochondrial genome, matching nad2 and rns + nad5 respectively. The remaining 126 contigs form a single cloud at 340x to 430x depth and GC 0.60 to 0.65.

**Figure S6.**
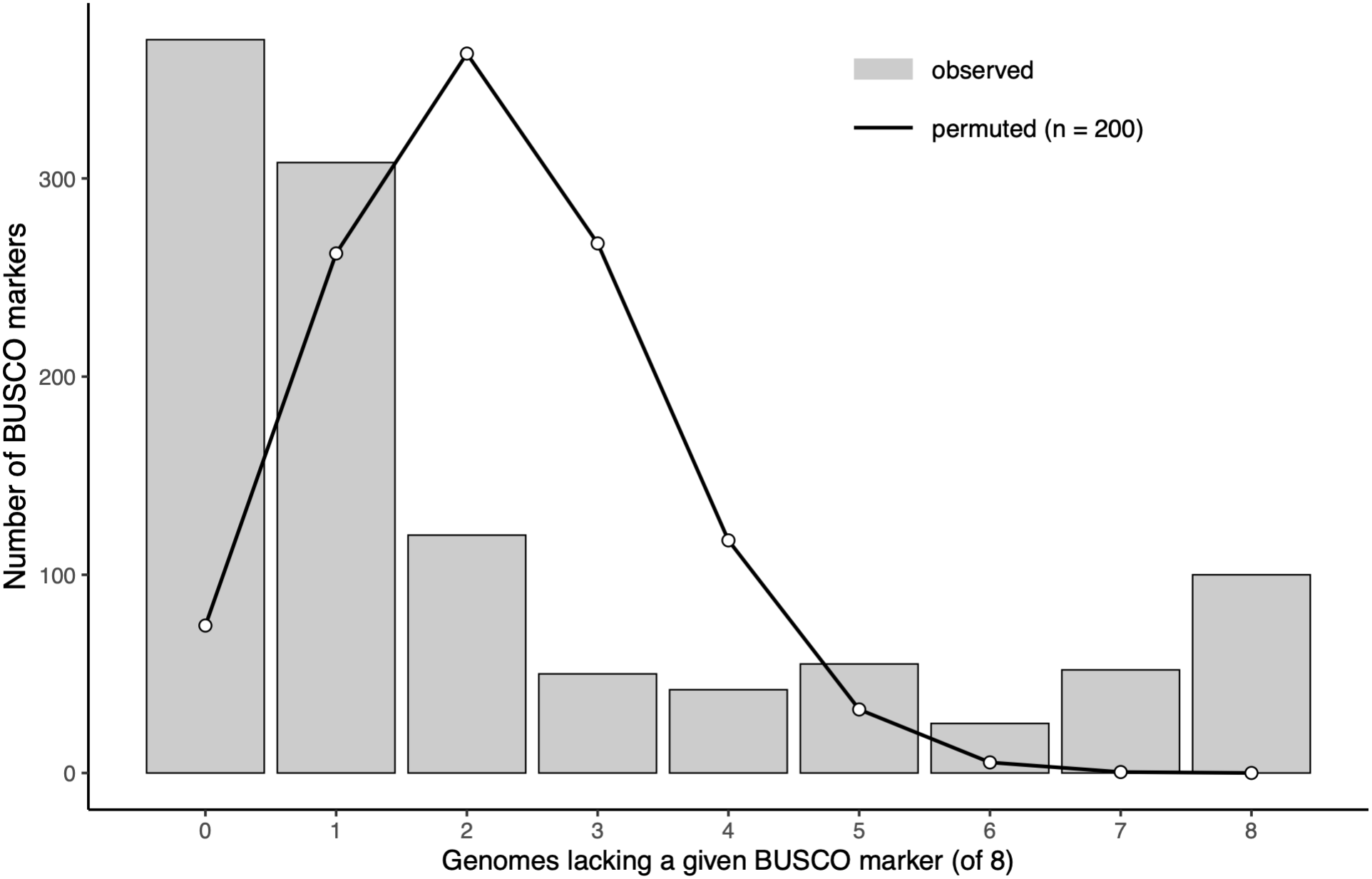
BUSCO markers are shared rather than independently missing. Distribution of the number of genomes lacking a specific BUSCO marker in *fungi_odb12*, observed against a null generated by shuffling marker status within genomes over 200 permutations. 152 markers are absent from seven or more genomes against a permuted expectation of 0.49 marker.

**Figure S7.**
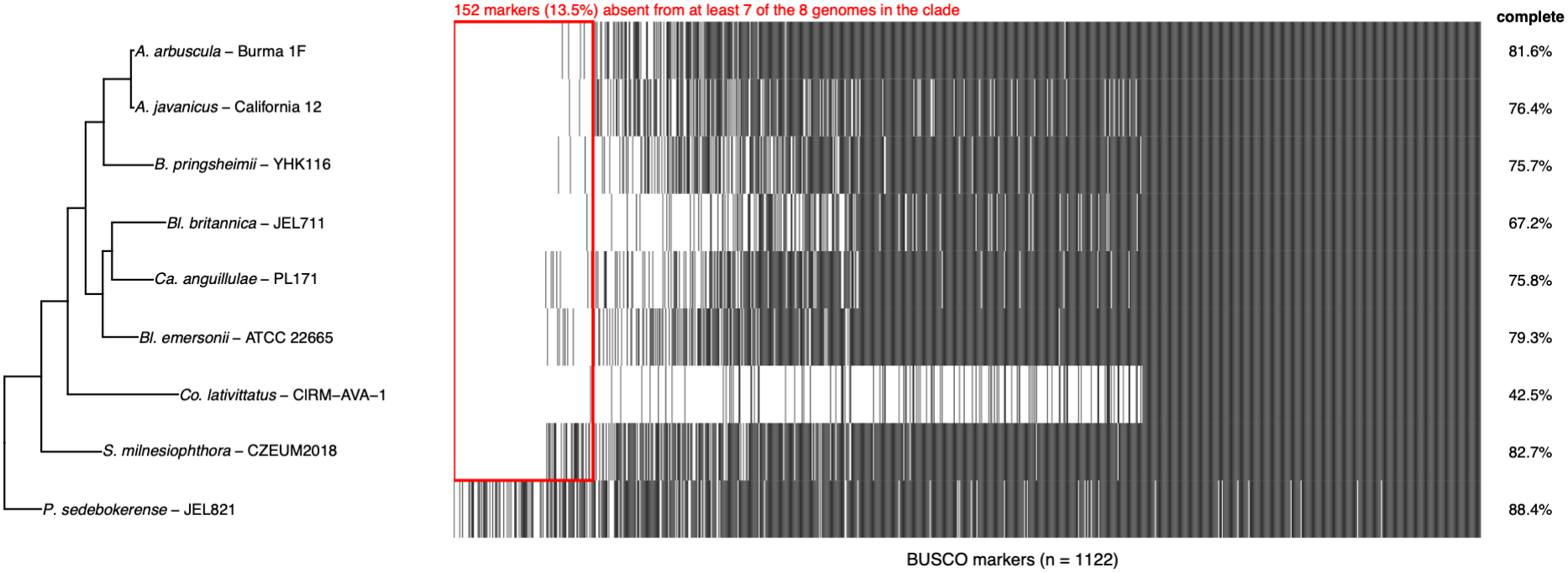
BUSCO marker status across Blastocladiomycota. Status of each of the 1,122 markers of the fungi_odb12 set in each genome, with single-copy and duplicated markers combined as complete and shown as filled black cells. Columns are ordered by the number of genomes lacking the marker, counting only the eight Blastocladiomycetes genomes, so the shared component reads left to right. The red box encloses those eight genomes and the 152 markers (13.5%) missing or fragmented in at least seven of them.

**Figure S8.**
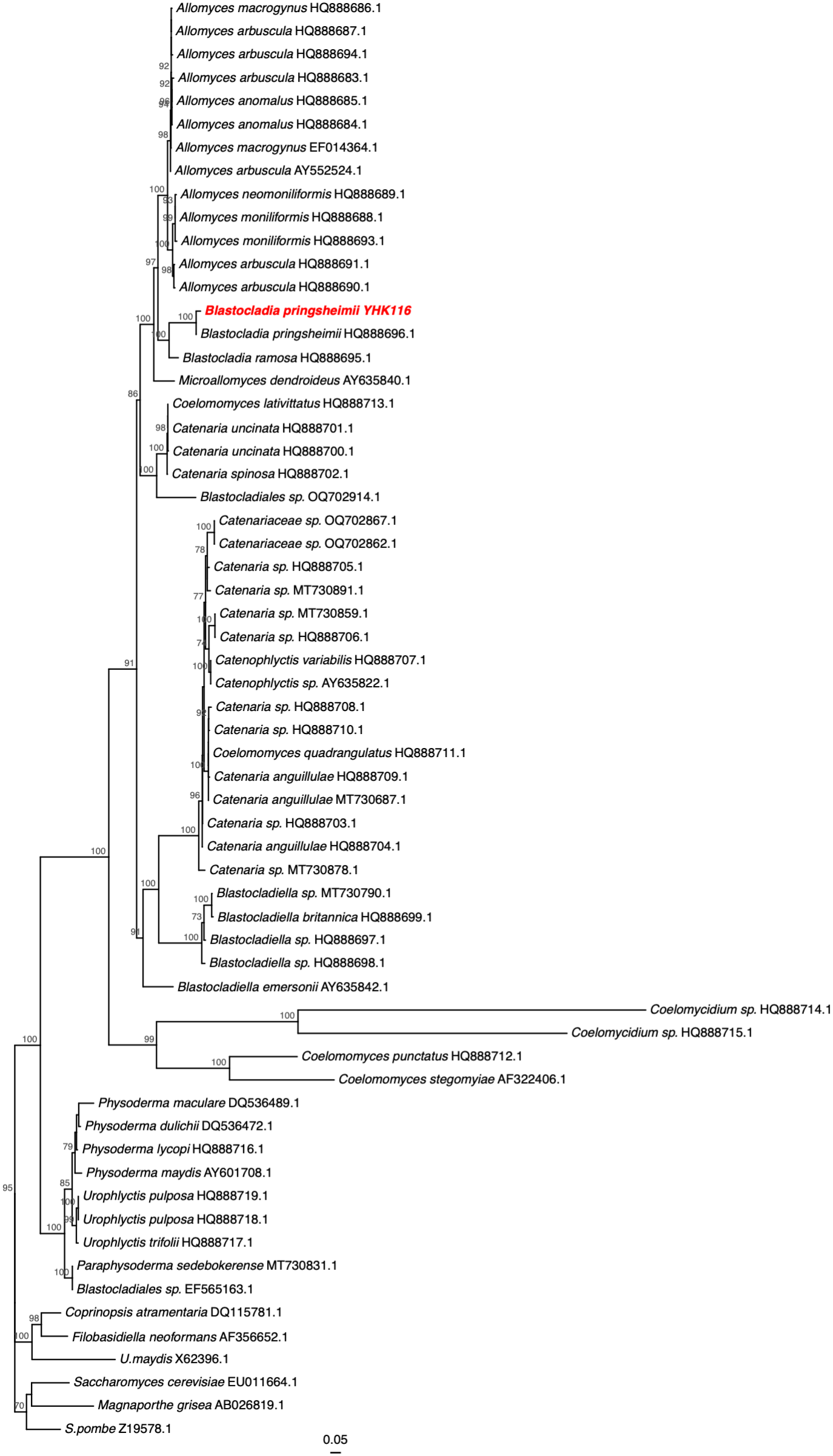
Maximum likelihood phylogeny of the 18S ribosomal RNA gene. The alignment holds 62 sequences comprising the Blastocladiomycota taxa previously published, together with the new amplicon sequenced from *Blastocladia pringsheimii* YHK116 in this study. The tree was inferred with IQ-TREE under TIM3+F+R4 and rooted on the Dikarya. Node values are ultrafast bootstrap percentages from 1,000 replicates and are shown only where support reaches 70. Tip labels give the organisms as currently recorded in GenBank followed by the accession. The scale bar is 0.05 substitutions per site.

**Figure S9.**
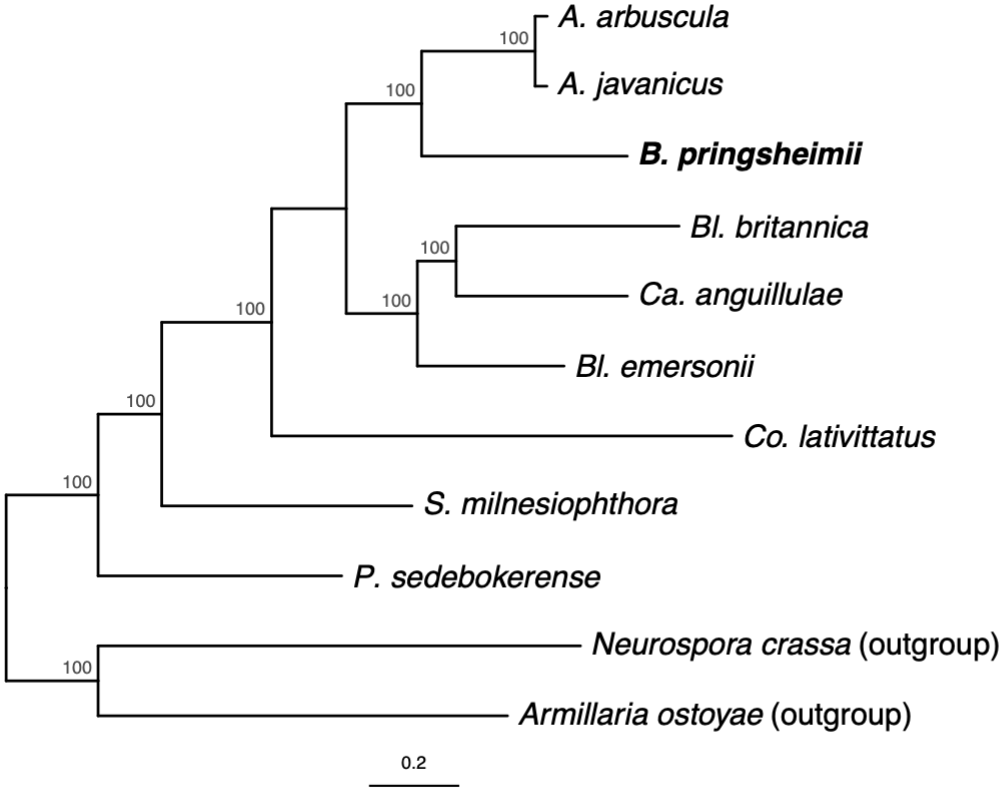
Species phylogeny of the Blastocladiomycota. Maximum likelihood tree inferred with IQ-TREE 2 from a concatenated supermatrix of 701 single-copy orthogroups totaling 565,551 amino acid sites. Node labels are ultrafast bootstrap support from 1,000 replicates.

**Figure S10.**
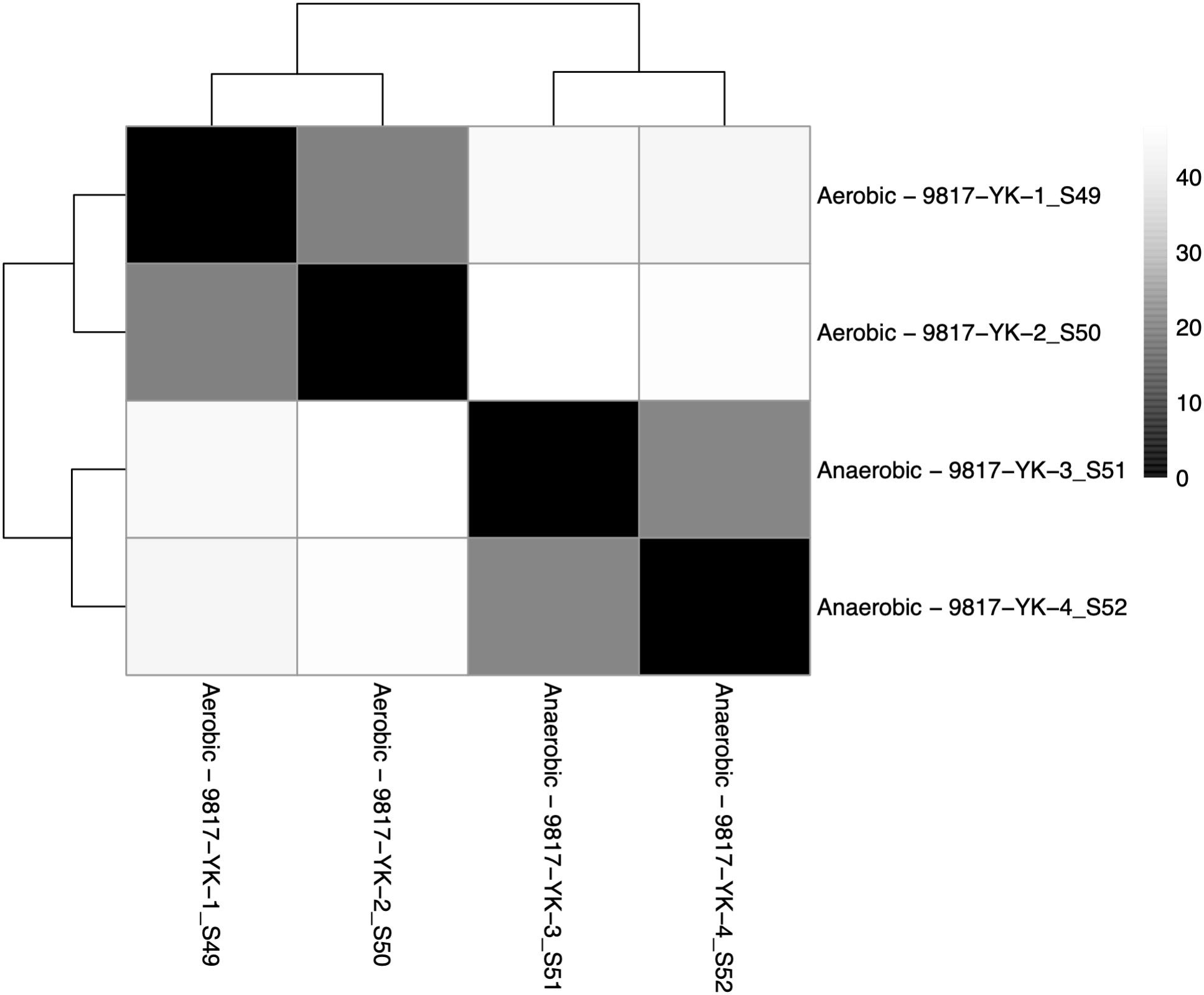
Sample distances in the RNA-seq experiment. Euclidean distances calculated from log-scale transcript counts among the four libraries.

**Figure S11.**
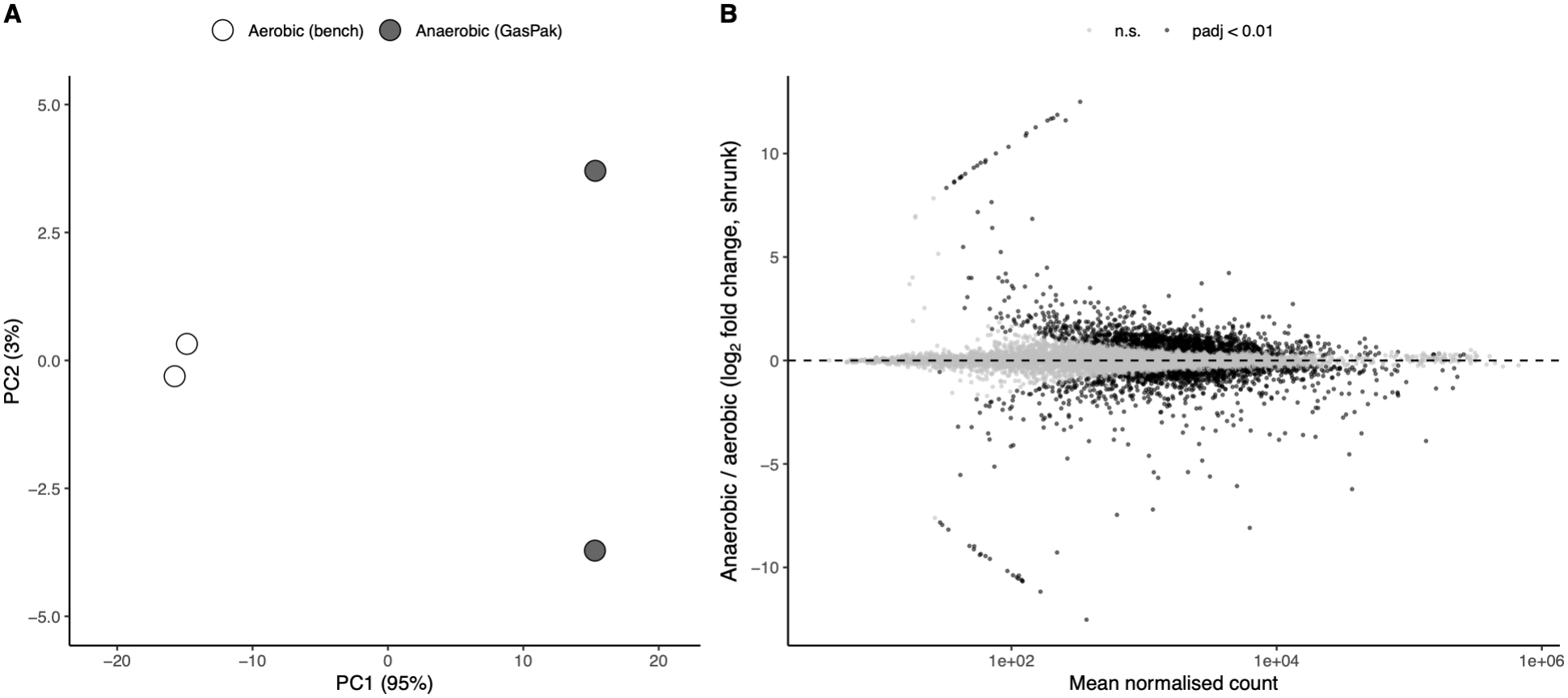
Quality of the RNA-seq experiment. (A) Principal component analysis of RNA seq runs by log-scale transcript counts as variables. The first principal component accounts for 95% of variance and separates the two conditions. (B) Fold change against mean normalized count using apeglm-shrunken estimates. Transcripts significant at an adjusted P of 0.01 are shaded.

**Figure S12.**
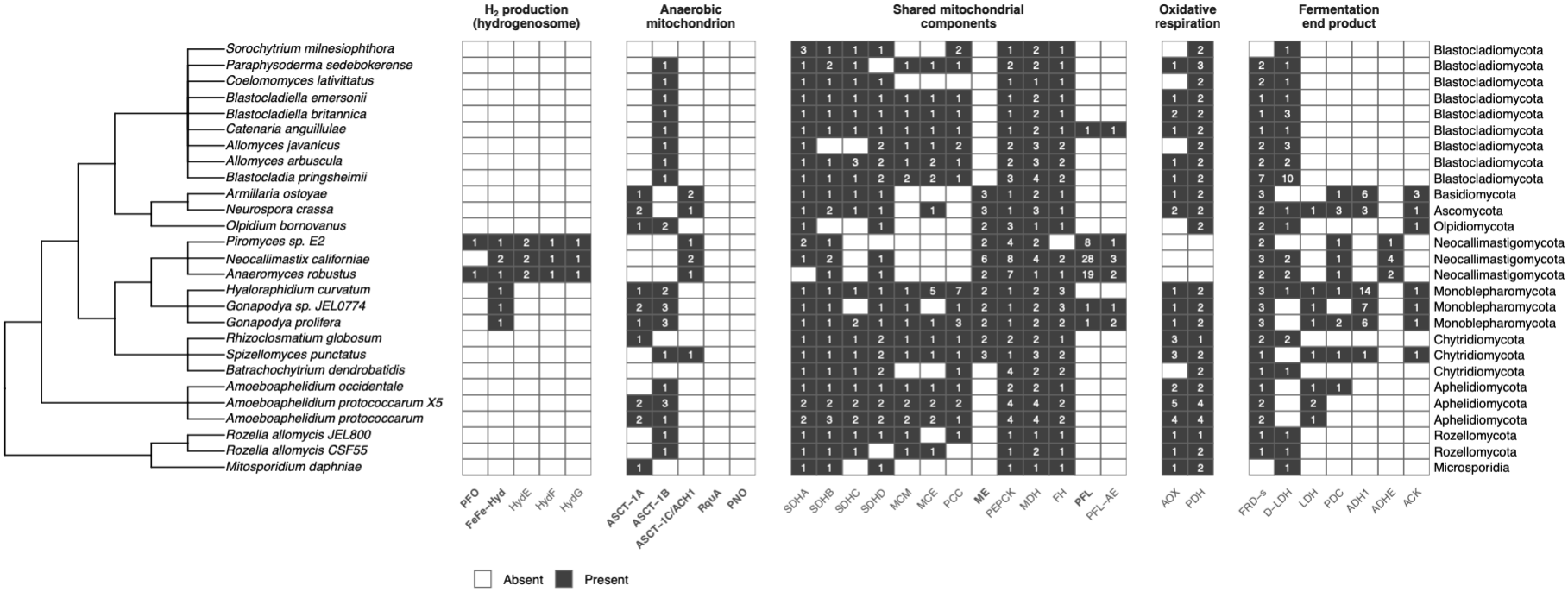
Energy metabolism marker distributions across the fungal phyla. The heatmap shows 32 markers for core energy metabolism and common enzymes gained toward the evolution of anaerobiosis in 27 genomes spanning ten fungal phyla. A cell is filled if at least one copy of the gene is present in the respective genome, and the gene count is printed on the cell. The diagnostic enzyme of each group is in bold. Genomes are ordered by the phylum-level topology as a cladogram with genomes within a phylum as a polytomy and branch lengths not to scale. ACK, acetate kinase; ADH1, alcohol dehydrogenase (NADH) class I; ADHE, bifunctional alcohol dehydrogenase E; AOX, alternative oxidase; ASCT-1A, acetate:succinate CoA-transferase subfamily 1A; ASCT-1B, acetate:succinate CoA-transferase subfamily 1B; ASCT-1C/ACH1, acetyl-CoA hydrolase clade; D-LDH, D-lactate dehydrogenase; FeFe-Hyd, iron-only hydrogenase; FH, fumarase; FRD-s, soluble fumarate reductase; HydE, HydF, HydG, [FeFe]-hydrogenase maturases; LDH, lactate dehydrogenase; MCE, methylmalonyl-CoA epimerase; MCM, methylmalonyl-CoA mutase; MDH, malate dehydrogenase; ME, malic enzyme; PCC, propionyl-CoA carboxylase; PDC, pyruvate decarboxylase; PDH, pyruvate dehydrogenase complex; PEPCK, phosphoenolpyruvate carboxykinase; PFL, pyruvate:formate lyase; PFL-AE, PFL-activating enzyme; PFO, pyruvate:ferredoxin oxidoreductase; PNO, pyruvate:NADP⁺ oxidoreductase; SDHA, SDHB, SDHC, SDHD, succinate dehydrogenase flavoprotein, iron-sulphur, and large and small cytochrome b subunits.

**Figure S13.**
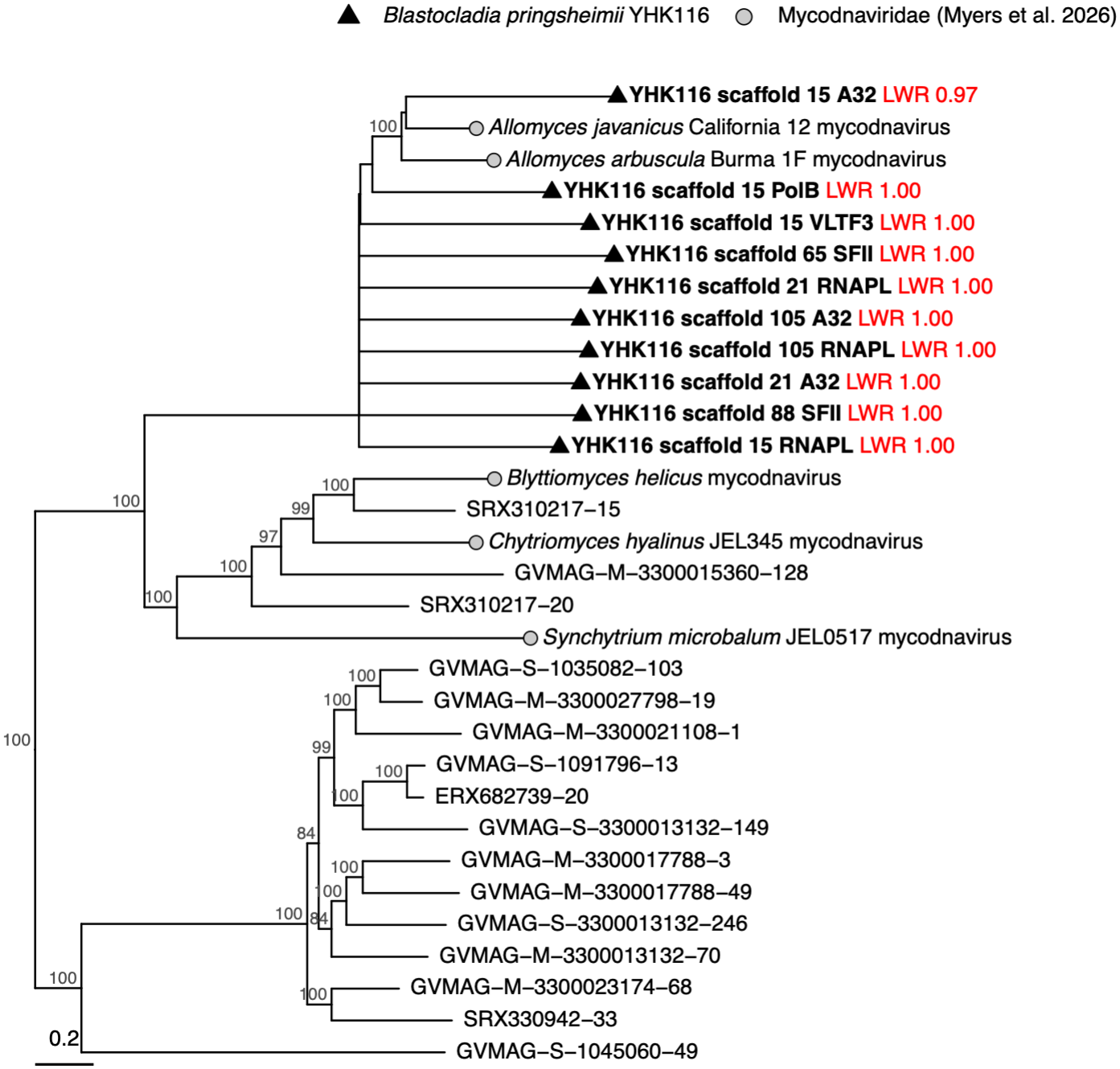
The NCLDV proteins in *Blastocladia pringsheimii* YHK116 placed on the mycovirus reference tree. Nucleocytoplasmic large DNA viruses (NCLDV) proteins from the five viral regions which have corresponding block in the published GVOG7 supermatrix (Myers et al. 2026) were placed to the published phylogeny of the GVOG7 supermatrix using Evolutionary Placement Algorithm (EPA-ng). The tips were placed on the edge of reference phylogeny whose model parameters and branch lengths were re-optimized by the same model as EPA-ng. All 10 proteins confidently placed (likelihood weight ratio> 0.97) are inside Mycodnaviridae clade, at least one protein from each region included. The other 3 proteins cannot be confidently placed (likelihood weight ratio ≤ 0.25). The subtree shows 31 tips of Mycodnaviridae clade and its sister group among 1,328 tips in the whole reference phylogeny.

**Figure S14.**
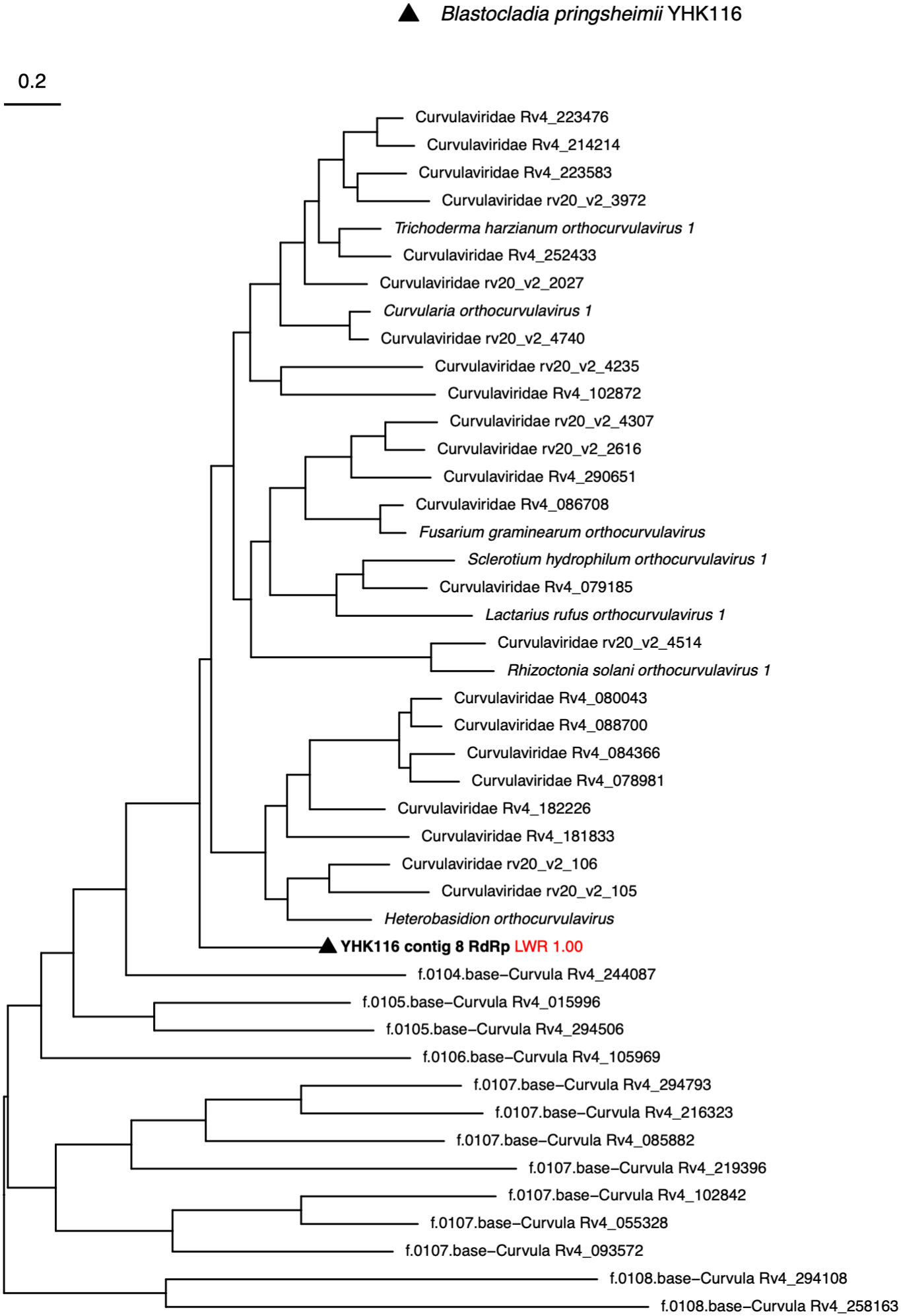
The RdRp in *Blastocladia pringsheimii* YHK116 placed on the RNA virus reference tree. The *RdRp* on contig 8 was placed in the published *RdRp* phylogeny from RNA Viruses in Metatranscriptomes (RVMT) (Neri et al. 2022) using Evolutionary Placement Algorithm (EPA-ng). The tip was placed on the edge of the reference phylogeny, whose model parameters and branch lengths were re-optimized under the same model as EPA-ng. The *RdRp* is confidently placed (likelihood weight ratio 1.00) within the basal group of Curvulaviridae. The subtree shows 44 tips of the Curvulaviridae clade among 4,384 tips in the Duplopiviricetes subtree.

**Table S1. Repeat annotation by repeat class.**

**Table S2. The 152 fungi_odb12 markers absent from at least seven of the eight Blastocladiomycetes genomes.**

**Table S3. Assembly and annotation statistics of the genomes compared in this study.**

**Table S4. PAML branch model tests on the mitochondrial protein-coding genes.**

**Table S5. KEGG pathway enrichment among treatments.**

**Table S6. The most enriched GO biological process terms among treatments**

**Table S7. Differential expression of energy metabolism genes between anaerobic and aerobic growth.**

**Table S8. Genes recovered by each marker of the energy metabolism marker set.**

**Table S9. Gene assignments of the ancestral traits**

**Table S10. Viral hits recovered from the RNA-seq assembly.**

**Table S11. Sequences used in the 18S rDNA phylogeny.**

**Table S12. Sources and assembly routes of the mitochondrial genomes compared.**

**Table S13. The marker set and the defining rules of each marker.**

**Table S14. Accessions of reference sequences of EFL and eEF1A.**

## Reference

Alexa A, Rahnenführer J, Lengauer T. 2006. Improved scoring of functional groups from gene expression data by decorrelating GO graph structure. Bioinformatics. 22(13):1600– 1607. 10.1093/bioinformatics/btl140

Altschul SF et al. 1990. Basic local alignment search tool. Journal of Molecular Biology. 215(3):403–410. 10.1016/S0022-2836(05)80360-2

Amses KR et al. 2022. Diploid-dominant life cycles characterize the early evolution of Fungi. Proceedings of the National Academy of Sciences. 119(36):e2116841119. 10.1073/pnas.2116841119

Andersson JO et al. 2003. Phylogenetic Analyses of Diplomonad Genes Reveal Frequent Lateral Gene Transfers Affecting Eukaryotes. Current Biology. 13(2):94–104. 10.1016/S0960-9822(03)00003-4

Atteia A, Van Lis R, Tielens AGM, Martin WF. 2013. Anaerobic energy metabolism in unicellular photosynthetic eukaryotes. Biochimica et Biophysica Acta (BBA) -Bioenergetics. 1827(2):210–223. 10.1016/j.bbabio.2012.08.002

Aylward FO, Moniruzzaman M, Ha AD, Koonin EV. 2021. A Phylogenomic Framework for Charting the Diversity and Evolution of Giant Viruses. 2021.05.05.442809 [accessed 2026 Oct 27]. https://www.biorxiv.org/content/10.1101/2021.05.05.442809v1. 10.1101/2021.05.05.442809

Barbera P et al. 2019. EPA-ng: Massively Parallel Evolutionary Placement of Genetic Sequences. Syst Biol. 68(2):365–369. 10.1093/sysbio/syy054

Bessey EA. 1939. Isoplanogametes in Blastocladia. Mycologia. 31(3):308–309. 10.1080/00275514.1939.12017345

Blackwell E. 1940. A life cycle of Blastocladia pringsheimii reinsch. Transactions of the British Mycological Society. 24(1):68–86. 10.1016/S0007-1536(40)80021-1

Camilo CM, Gomes SL. 2010. Transcriptional Response to Hypoxia in the Aquatic Fungus Blastocladiella emersonii. Eukaryot Cell. 9(6):915–925. 10.1128/EC.00047-10

Cantalapiedra CP et al. 2021. eggNOG-mapper v2: Functional Annotation, Orthology Assignments, and Domain Prediction at the Metagenomic Scale. Mol Biol Evol. 38(12):5825–5829. 10.1093/molbev/msab293

Cantino EC. 1949. The physiology of the aquatic phycomycete, Blastocladia pringsheimii, with emphasis on its nutrition and metabolism. American Journal of Botany. [published online ahead of print]. 10.1002/J.1537-2197.1949.TB05236.X

Challis R et al. 2020. BlobToolKit – Interactive Quality Assessment of Genome Assemblies. G3 Genes|Genomes|Genetics. 10(4):1361–1374. 10.1534/g3.119.400908

Dashko S, Zhou N, Compagno C, Piškur J. 2014. Why, when, and how did yeast evolve alcoholic fermentation? FEMS Yeast Res. 14(6):826–832. 10.1111/1567-1364.12161

DeRisi JL, Iyer VR, Brown PO. 1997. Exploring the Metabolic and Genetic Control of Gene Expression on a Genomic Scale. Science. 278(5338):680–686. 10.1126/science.278.5338.680

Dierckxsens N, Mardulyn P, Smits G. 2016. NOVOPlasty: *de novo* assembly of organelle genomes from whole genome data. Nucleic Acids Res. gkw955. 10.1093/nar/gkw955

Dirks AC et al. 2026. Rediscovery of the tardigrade pathogen *Sorochytrium milnesiophthora*, a blastoclad boasting the longest-known fungal internal transcribed spacer. Mycologia. 118(3):623–637. 10.1080/00275514.2025.2611368

Eddy SR. 2011. Accelerated Profile HMM Searches Pearson WR, editor. PLoS Comput Biol. 7(10):e1002195. 10.1371/journal.pcbi.1002195

Emerson R. 1958. Mycological Organization. Mycologia. 50(5):589–621. 10.2307/3756168

Emerson R, Cantino EC. 1948. The Isolation, Growth, and Metabolism of Blastocladia in Pure Culture. American Journal of Botany. 35(3):157–171. 10.2307/2438239

Emerson R, Natvig DO. 1981a. Adaptation of fungi to stagnant waters. The fungal community, its organization and role in the ecosystem. 109–128

Emerson R, Natvig DO. 1981b. Adaptation of fungi to stagnant waters. The fungal community, its organization and role in the ecosystem. 109–128

Emerson R, Weston WH. 1967. Aqualinderella Fermentans Gen. Et Sp. Nov., a Phycomycete Adapted to Stagnant Waters. I. Morphology and Occurrence in Nature. American Journal of Botany. 54(6):702–719. 10.1002/j.1537-2197.1967.tb10692.x

Emms DM, Kelly S. 2019. OrthoFinder: phylogenetic orthology inference for comparative genomics. Genome Biol. 20(1):238. 10.1186/s13059-019-1832-y

Ettinger CL et al. 2023. Genomes and transcriptomes help unravel the complex life cycle of the blastoclad fungus, *Coelomomyces lativittatus*, an obligate parasite of mosquitoes and microcrustaceans. Mycologia. 115(5):630–647. 10.1080/00275514.2023.2228182

Flynn JM et al. 2020. RepeatModeler2 for automated genomic discovery of transposable element families. Proc Natl Acad Sci USA. 117(17):9451–9457. 10.1073/pnas.1921046117

Gawryluk RMR, Stairs CW. 2021. Diversity of electron transport chains in anaerobic protists. Biochimica et Biophysica Acta (BBA) - Bioenergetics. 1862(1):148334. 10.1016/j.bbabio.2020.148334

Gleason FH, Fell P, Gordon GL. 2002. The ultrastructure of mitochondria in Blastocladia pringsheimii Reinsch. Australasian Mycologist. 21:41–44

Gleason FH, Gordon GLR. 1989. Anaerobic growth and fermentation in Blastocladia. Mycologia. [published online ahead of print]. 10.1080/00275514.1989.12025826

Grigoriev IV et al. 2013. MycoCosm portal: gearing up for 1000 fungal genomes. Nucleic Acids Research. 42(D1):D699–D704. 10.1093/nar/gkt1183

Guan D et al. 2020. Identifying and removing haplotypic duplication in primary genome assemblies Valencia A, editor. Bioinformatics. 36(9):2896–2898. 10.1093/bioinformatics/btaa025

Hagman A, Säll T, Compagno C, Piskur J. 2013. Yeast “Make-Accumulate-Consume” Life Strategy Evolved as a Multi-Step Process That Predates the Whole Genome Duplication Fairhead C, editor. PLoS ONE. 8(7):e68734. 10.1371/journal.pone.0068734

Hayashi S. 2023. Multiple layers of gene-expression regulatory mechanisms during fermentation and respiration. In: Morata A, Loira I, González C, Escott C, editors. New Advances in Saccharomyces. IntechOpen [accessed 2026 Oct 28]. https://www.intechopen.com/chapters/1154798. 10.5772/intechopen.1003912

Held AA, Emerson R, Fuller M, Gleason FH. 1969. Blastocladia and Aqualinderella: Fermentative Water Molds with High Carbon Dioxide Optima. Science. [published online ahead of print]. 10.1126/SCIENCE.165.3894.706

Holwerda DA, De Zwaan A. 1980. On the role of fumarate reductase in anaerobic carbohydrate catabolism of Mytilus edulis L. Comparative Biochemistry and Physiology Part B: Comparative Biochemistry. 67(3):447–453. 10.1016/0305-0491(80)90332-6

Hu J, Fan J, Sun Z, Liu S. 2020. NextPolish: a fast and efficient genome polishing tool for long-read assembly Berger B, editor. Bioinformatics. 36(7):2253–2255. 10.1093/bioinformatics/btz891

Hug LA, Stechmann A, Roger AJ. 2010. Phylogenetic Distributions and Histories of Proteins Involved in Anaerobic Pyruvate Metabolism in Eukaryotes. Molecular Biology and Evolution. 27(2):311–324. 10.1093/molbev/msp237

James TY et al. 2006. A molecular phylogeny of the flagellated fungi (Chytridiomycota) and description of a new phylum (Blastocladiomycota). Mycologia. 98(6):860–871. 10.1080/15572536.2006.11832616

James TY, Porter TM, Martin WW. 2014. 7 Blastocladiomycota. In: McLaughlin DJ, Spatafora JW, editors. Systematics and Evolution: Part A. Springer; p 177–207 (The Mycota). [accessed 2023 Feb 1]. 10.1007/978-3-642-55318-9_7. 10.1007/978-3-642-55318-9_7

Jonathan M. Palmer, Jason E. Stajich. 2026. Automatic assembly for the fungi (AAFTF): genome assembly pipeline. [accessed 2026 Sept 17]. https://zenodo.org/doi/10.5281/zenodo.21877144. 10.5281/ZENODO.21877144

Jones P et al. 2014. InterProScan 5: genome-scale protein function classification. Bioinformatics. 30(9):1236–1240. 10.1093/bioinformatics/btu031

Karapliafis D et al. 2026. RdRpCATCH: a unified resource for RNA virus discovery using viral RNA-dependent RNA polymerase profile Hidden Markov models. NAR Genomics and Bioinformatics. 8(3):lqag076. 10.1093/nargab/lqag076

Katoh K, Standley DM. 2013. MAFFT Multiple Sequence Alignment Software Version 7: Improvements in Performance and Usability. Molecular Biology and Evolution. 30(4):772– 780. 10.1093/molbev/mst010

Keeling PJ, Inagaki Y. 2004. A class of eukaryotic GTPase with a punctate distribution suggesting multiple functional replacements of translation elongation factor 1α. Proc Natl Acad Sci USA. 101(43):15380–15385. 10.1073/pnas.0404505101

Kent WJ. 2002. BLAT —The BLAST -Like Alignment Tool. Genome Res. 12(4):656–664. 10.1101/gr.229202

Kokot M, Długosz M, Deorowicz S. 2017. KMC 3: counting and manipulating *k* -mer statistics Berger B, editor. Bioinformatics. 33(17):2759–2761. 10.1093/bioinformatics/btx304

Kolmogorov M, Yuan J, Lin Y, Pevzner PA. 2019. Assembly of long, error-prone reads using repeat graphs. Nat Biotechnol. 37(5):540–546. 10.1038/s41587-019-0072-8

Koren S et al. 2017. Canu: scalable and accurate long-read assembly via adaptive *k* -mer weighting and repeat separation. Genome Res. 27(5):722–736. 10.1101/gr.215087.116

Kozlov AM et al. 2019. RAxML-NG: a fast, scalable and user-friendly tool for maximum likelihood phylogenetic inference. Bioinformatics. 35(21):4453–4455. 10.1093/bioinformatics/btz305

Lang BF et al. 2023. Mitochondrial genome annotation with MFannot: a critical analysis of gene identification and gene model prediction. Front Plant Sci. 14 [accessed 2026 Sept 19]. https://www.frontiersin.org/journals/plant-science/articles/10.3389/fpls.2023.1222186/full. 10.3389/fpls.2023.1222186

Larralde M. 2022. Pyrodigal: Python bindings and interface to Prodigal, an efficient method for gene prediction in prokaryotes. Journal of Open Source Software. 7(72):4296. 10.21105/joss.04296

Leonard G et al. 2022. A Genome Sequence Assembly of the Phototactic and Optogenetic Model Fungus *Blastocladiella emersonii* Reveals a Diversified Nucleotide-Cyclase Repertoire Jason S, editor. Genome Biology and Evolution. 14(12):evac157. 10.1093/gbe/evac157

Li H, Durbin R. 2009. Fast and accurate short read alignment with Burrows–Wheeler transform. Bioinformatics. 25(14):1754–1760. 10.1093/bioinformatics/btp324

Lingle WL, Barstow WE. 1983. Ultrastructure of the zoospore of *Blastocladia ramosa* (Blastocladiales). Can J Bot. 61(12):3502–3513. 10.1139/b83-395

Love MI, Huber W, Anders S. 2014. Moderated estimation of fold change and dispersion for RNA-seq data with DESeq2. Genome Biol. 15(12):550. 10.1186/s13059-014-0550-8

Loytynoja A. 2014. Phylogeny-aware alignment with PRANK. In: Russell DJ, editor. Multiple Sequence Alignment Methods. Vol. 1079. 2013/10/31 edn Humana Press; p 155–170 (Walker JM, editor. Methods in Molecular Biology). https://www.ncbi.nlm.nih.gov/pubmed/24170401. 10.1007/978-1-62703-646-7_10

Mariotti M, Guigó R. 2010. Selenoprofiles: profile-based scanning of eukaryotic genome sequences for selenoprotein genes. Bioinformatics. 26(21):2656–2663. 10.1093/bioinformatics/btq516

Mariotti M, Salinas G, Gabaldón T, Gladyshev VN. 2019. Utilization of selenocysteine in early-branching fungal phyla. Nat Microbiol. 4(5):759–765. 10.1038/s41564-018-0354-9

Martin M. 2011. Cutadapt removes adapter sequences from high-throughput sequencing reads. EMBnet j. 17(1):10. 10.14806/ej.17.1.200

Martin W, Müller M. 1998. The hydrogen hypothesis for the first eukaryote. Nature. 392(6671):37–41. 10.1038/32096

Medina EM et al. 2016. Punctuated evolution and transitional hybrid network in an ancestral cell cycle of fungi. eLife. 5:e09492. 10.7554/eLife.09492

Meleshko D, Hajirasouliha I, Korobeynikov A. 2021. coronaSPAdes: from biosynthetic gene clusters to RNA viral assemblies Robinson P, editor. Bioinformatics. 38(1):1–8. 10.1093/bioinformatics/btab597

Minh BQ et al. 2020. IQ-TREE 2: New Models and Efficient Methods for Phylogenetic Inference in the Genomic Era Teeling E, editor. Molecular Biology and Evolution. 37(5):1530–1534. 10.1093/molbev/msaa015

Mönttinen HAM, Bicep C, Williams TA, Hirt RP. 2021. The genomes of nucleocytoplasmic large DNA viruses: viral evolution writ large. Microbial Genomics. 7(9) [accessed 2026 Oct 27]. https://www.microbiologyresearch.org/content/journal/mgen/10.1099/mgen.0.000649. 10.1099/mgen.0.000649

Müller M et al. 2012. Biochemistry and Evolution of Anaerobic Energy Metabolism in Eukaryotes. Microbiol Mol Biol Rev. 76(2):444–495. 10.1128/MMBR.05024-11

Muñoz-Gómez SA. 2023. Energetics and evolution of anaerobic microbial eukaryotes. Nat Microbiol. 8(2):197–203. 10.1038/s41564-022-01299-2

Murphy CL et al. 2019. Horizontal Gene Transfer as an Indispensable Driver for Evolution of Neocallimastigomycota into a Distinct Gut-Dwelling Fungal Lineage Druzhinina IS, editor. Appl Environ Microbiol. 85(15):e00988–19. 10.1128/AEM.00988-19

Myers JM et al. 2026. Mycodnaviridae is a clade of giant viruses that persistently infect zoosporic fungi Zanders SE, editor. PLoS Biol. 24(8):e3003937. 10.1371/journal.pbio.3003937

Needham DM et al. 2019. A distinct lineage of giant viruses brings a rhodopsin photosystem to unicellular marine predators. Proc Natl Acad Sci U S A. 116(41):20574– 20583. 10.1073/pnas.1907517116

Neri U et al. 2022. Expansion of the global RNA virome reveals diverse clades of bacteriophages. Cell. 185(21):4023–4037.e18. 10.1016/j.cell.2022.08.023

Nguyen NH et al. 2013. The *Helvella lacunosa* species complex in western North America: cryptic species, misapplied names and parasites. Mycologia. 105(5):1275–1286. 10.3852/12-391

Otero L et al. 2019. Complex I and II Subunit Gene Duplications Provide Increased Fitness to Worms. Front Genet. 10:1043. 10.3389/fgene.2019.01043

Palmer JM, Stajich J. 2020. Funannotate v1.8.1: Eukaryotic genome annotation. [accessed 2026 Sept 17]. https://zenodo.org/record/1134477. 10.5281/ZENODO.1134477

Patro R et al. 2017. Salmon provides fast and bias-aware quantification of transcript expression. Nat Methods. 14(4):417–419. 10.1038/nmeth.4197

Pfeiffer T, Morley A. 2014. An evolutionary perspective on the Crabtree effect. Front Mol Biosci. 1 [accessed 2026 Oct 29]. https://www.frontiersin.org/journals/molecular-biosciences/articles/10.3389/fmolb.2014.00017/full. 10.3389/fmolb.2014.00017

Pfeiffer T, Schuster S, Bonhoeffer S. 2001. Cooperation and Competition in the Evolution of ATP-Producing Pathways. Science. 292(5516):504–507. 10.1126/science.1058079

Piškur J et al. 2006. How did *Saccharomyces* evolve to become a good brewer? Trends in Genetics. 22(4):183–186. 10.1016/j.tig.2006.02.002

Porter TM et al. 2011. Molecular phylogeny of the Blastocladiomycota (Fungi) based on nuclear ribosomal DNA. Fungal Biology. 115(4–5):381–392. 10.1016/j.funbio.2011.02.004

Powell MJ. 2017. Blastocladiomycota. In: Archibald JM, Simpson AGB, Slamovits CH, editors. Handbook of the Protists. Springer International Publishing; p 1497–1521 [accessed 2026 Sept 17]. http://link.springer.com/10.1007/978-3-319-28149-0_17. 10.1007/978-3-319-28149-0_17

Price MN, Dehal PS, Arkin AP. 2010. FastTree 2 – Approximately Maximum-Likelihood Trees for Large Alignments Poon AFY, editor. PLoS ONE. 5(3):e9490. 10.1371/journal.pone.0009490

Purohit K, Turian G. 1972. d(-)-Lactate dehydrogenase from Allomyces. Archiv Mikrobiol. 84(4):287–300. 10.1007/BF00409078

Ranallo-Benavidez TR, Jaron KS, Schatz MC. 2020. GenomeScope 2.0 and Smudgeplot for reference-free profiling of polyploid genomes. Nat Commun. 11(1):1432. 10.1038/s41467-020-14998-3

Reinsch P. 1877. Beobachtungen über einige neue Saprolegnieae, über die Parasiten in Desmidienzellen und über die Stachelkugeln in Achlyaschläuchen. Jahrbücher für wissenschaftliche Botanik. 11(2):291

Rivedal E, Sanner T. 1978. Properties of d-lactate dehydrogenase from *Blastocladiella emersonii*. Experimental Mycology. 2(4):337–345. 10.1016/S0147-5975(78)80004-8

Roger AJ, Muñoz-Gómez SA, Kamikawa R. 2017. The Origin and Diversification of Mitochondria. Current Biology. 27(21):R1177–R1192. 10.1016/j.cub.2017.09.015

Santesmasses D, Mariotti M, Guigó R. 2017. Computational identification of the selenocysteine tRNA (tRNASec) in genomes Gough J, editor. PLoS Comput Biol. 13(2):e1005383. 10.1371/journal.pcbi.1005383

Saruta F et al. 1995. Stage-specific Isoforms of Complex II (Succinate-Ubiquinone Oxidoreductase) in Mitochondria from the Parasitic Nematode, Ascaris suum. Journal of Biological Chemistry. 270(2):928–932. 10.1074/jbc.270.2.928

Seto K et al. 2023. A combined microscopy and single-cell sequencing approach reveals the ecology, morphology, and phylogeny of uncultured lineages of zoosporic fungi Casadevall A, editor. mBio. e01313–23. 10.1128/mbio.01313-23

Simão FA et al. 2015. BUSCO: assessing genome assembly and annotation completeness with single-copy orthologs. Bioinformatics. 31(19):3210–3212. 10.1093/bioinformatics/btv351

Soneson C, Love MI, Robinson MD. 2015. Differential analyses for RNA-seq: transcript-level estimates improve gene-level inferences. F1000Res. 4:1521. 10.12688/f1000research.7563.1

Stairs CW et al. 2018. Microbial eukaryotes have adapted to hypoxia by horizontal acquisitions of a gene involved in rhodoquinone biosynthesis. eLife. 7:e34292. 10.7554/eLife.34292

Stairs CW, Leger MM, Roger AJ. 2015. Diversity and origins of anaerobic metabolism in mitochondria and related organelles. Phil Trans R Soc B. 370(1678):20140326. 10.1098/rstb.2014.0326

Stairs CW, Roger AJ, Hampl V. 2011. Eukaryotic Pyruvate Formate Lyase and Its Activating Enzyme Were Acquired Laterally from a Firmicute. Molecular Biology and Evolution. 28(7):2087–2099. 10.1093/molbev/msr032

Tegenfeldt F et al. 2025. OrthoDB and BUSCO update: annotation of orthologs with wider sampling of genomes. Nucleic Acids Res. 53(D1):D516–D522. 10.1093/nar/gkae987

Tielens AGM, Van Den Heuvel JM, Van Den Bergh SG. 1984. The energy metabolism of Fasciola hepatica during its development in the final host. Molecular and Biochemical Parasitology. 13(3):301–307. 10.1016/0166-6851(84)90121-X

White TJ, Bruns T, Lee S, Taylor J. 1990. AMPLIFICATION AND DIRECT SEQUENCING OF FUNGAL RIBOSOMAL RNA GENES FOR PHYLOGENETICS. In: PCR Protocols. Elsevier; p 315–322 [accessed 2026 Sept 17]. https://linkinghub.elsevier.com/retrieve/pii/B9780123721808500421. 10.1016/B978-0-12-372180-8.50042-1

Yang Z. 2007. PAML 4: Phylogenetic Analysis by Maximum Likelihood. Molecular Biology and Evolution. 24(8):1586–1591. 10.1093/molbev/msm088

Young MD, Wakefield MJ, Smyth GK, Oshlack A. 2010. Gene ontology analysis for RNA-seq: accounting for selection bias. Genome Biol. 11(2):R14. 10.1186/gb-2010-11-2-r14

Youssef NH et al. 2013. The Genome of the Anaerobic Fungus Orpinomyces sp. Strain C1A Reveals the Unique Evolutionary History of a Remarkable Plant Biomass Degrader. Appl Environ Microbiol. 79(15):4620–4634. 10.1128/AEM.00821-13

Zheng J et al. 2023. dbCAN3: automated carbohydrate-active enzyme and substrate annotation. Nucleic Acids Research. 51(W1):W115–W121. 10.1093/nar/gkad328

